# FastScan: Optical stabilization for high-throughput tile scan imaging in optical microscopy

**DOI:** 10.64898/2026.12.17.774466

**Authors:** Jon Verheyen, Robin Van den Eynde, Yasmin Dahdouh-Guebas, Lies De Groef, Peter Dedecker, Wim Vandenberg

## Abstract

Large area microscopy usually involves tile scanning, which leads to strong throughput limitations due to the sample motion and settling delays. We present the ‘FastScan’ concept, a way to dramatically speed up large-area imaging by keeping the sample in continuous motion without sacrificing image fidelity. We realize this concept using a simple optical module that can be easily added to existing optical microscopes, delivering a five- to tenfold improvement in imaging throughput. We model the expected FastScan improvement for a broad range of experimental conditions, showing that strong speedups can be achieved in many types of experiments. Through its combination of strong performance and instrumental simplicity, the FastScan can considerably enhance the imaging performed in areas such as life sciences research, manufacturing quality control, and medical diagnostics.

## Introduction

Optical microscopy is a key method in the life and material sciences. Many of the samples encountered are simultaneously large and highly structured, requiring the visualization of extended regions at a high spatial resolution.

A major challenge in such imaging is that the size of the microscope field of view (FOV) typically scales inversely with the spatial resolution.^1^ Common optical systems, for example, cannot image regions more than several hundred micrometers when using numerical apertures (NAs) of one or higher (Suppl. Fig. S1). Imaging larger samples therefore requires ‘tile scanning’, in which the sample is physically moved across the microscope field of view so that different sample regions can be acquired sequentially. The resulting images are then computationally combined into a single ‘stitched’ image.

The need for sample motion imposes considerable overhead on the overall measurement duration, because every image acquisition requires acceleration, deceleration, and settling of the motorized sample stage. In previous work on high-throughput structured illumination microscopy,^2^ for example, we found that over 80% of the measurement duration was spent waiting for sample motion and settling. We found that this observation applies more generally across many different methods and techniques.^3-7^ A systematic analysis of experimental results and technical specifications of motorized sample stages revealed that sample motion typically imposes 300 to 1000 ms overhead per image acquisition, with an average of around 500-600 ms (Suppl. Table S1 and Suppl. Fig. S2). These numbers significantly exceed the exposure times associated with typical imaging experiments, meaning that the time spent waiting on sample motion strongly exceeds that required for image acquisition. Furthermore, this overhead occurs in both high- and low-magnification imaging, being dominated by the stage settling time in the former, and by the movement duration in the latter (Suppl. Fig. S3). Clearly, this limitation has a major influence on many experiments and assays given the widespread need for large-area imaging as well as the high cost of optical instrumentation.

Several efforts have aimed to address this issue. One way is to modify the optical system in order to increase the size of the FOV without sacrificing spatial resolution, reducing the number of images that must be acquired to cover the sample. Several investigations have aimed to achieve this using either custom objectives^8-17^ or by repurposing photographic lenses.^18-21^ However, these solutions have almost exclusively focused on low or intermediate resolutions (NA ≤ 0.6) due to the difficulty in achieving this for high-NA imaging (Suppl. Fig. S1). The resulting components also tend to be incompatible with commercial microscopes because of their large sizes.

Another approach is to avoid the start-stop motion overhead by performing the full image acquisition on continuously moving samples. Ordinarily, this would render the images useless due to motion blurring.^22^ This can be addressed by using short exposure times or stroboscopic illumination, which works well for conventional (but slow) confocal imaging,^23-28^ but leads to strong reductions in the signal-to-noise ratio for widefield imaging.^29^ It can also be mitigated somewhat via computational means, as was done for brightfield images of H&E stained tissue,^30^ though with a significant reduction in image fidelity that is likely to worsen for the low photon counts inherent to methods such as fluorescence imaging.

Comparatively better results have been achieved by correcting the motion in hardware. Time delay and integration (TDI) cameras allow the measured signals to be shifted along the image sensor in conjunction with the sample movement. However, these cameras are typically expensive, require complex synchronization, and have reduced optical performance compared to their conventional counterparts.^31,32^ Furthermore, none of the methods discussed so far can be combined with microscopy modalities that intrinsically require non-simultaneous observations of the same FOV, such as structured illumination^2^ or temporal multiplexing.^33^

Such flexibility is easier to achieve by direct optical compensation of the sample motion using galvanometric or deformable mirrors. This was previously performed for photography^34,35^ and microscopy,^36^ though the microscopy compensation was affected by significant residual blur. A related approach was implemented for fluorescence microscopy,^37,38^ though the galvo mirror was positioned directly behind the objective, a location that is inaccessible in many imaging systems. This positioning also introduces optical aberrations and distortions, requires a large mirror that lowers the attainable scanning speed, and renders subsequent pupil planes unusable for applications such as beam shaping or confocal scanning (Suppl. Fig. S4). In flow cytometry,^39^ the optical stabilization of moving cells was implemented using a polygon mirror positioned in a conjugate plane of the objective back focal plane, though the exposure time could be no larger than 10 µs. All of the aforementioned implementations were also limited to low-resolution imaging (20× magnification or lower).

We realized that the ability to capture undistorted images from moving samples could strongly speed up many investigations, including challenging methods such as fluorescence imaging. In this work, we describe the ‘FastScan’, an optical add-on module that strongly increases tile-scanning throughput while preserving the image fidelity. We demonstrate the achievable performance on a range of samples, achieving a 5 to 10 times increases in throughput for single- and multicolor imaging. Furthermore, a detailed analysis of the imaging properties shows that these throughput increases are not limited to particular settings, but can be realized across a broad variety of experiments.

## Results and Discussion

### FastScan concept and design

The overall concept behind our method is shown in Figure 1A. The core idea is to acquire high-quality images on a continuously moving sample by optically compensating for the sample motion (Figure 1B). During every camera exposure, the position of a galvanometric (galvo) mirror is continuously adjusted such that the image of the camera sensor remains stationary with respect to the sample. We opted to position this galvo mirror in a plane conjugate to the back focal plane of the objective, a position that is accessible in most microscopes because it lies outside the microscope body, and that provides additional flexibility for the inclusion of additional optical elements.

**Figure 1:**
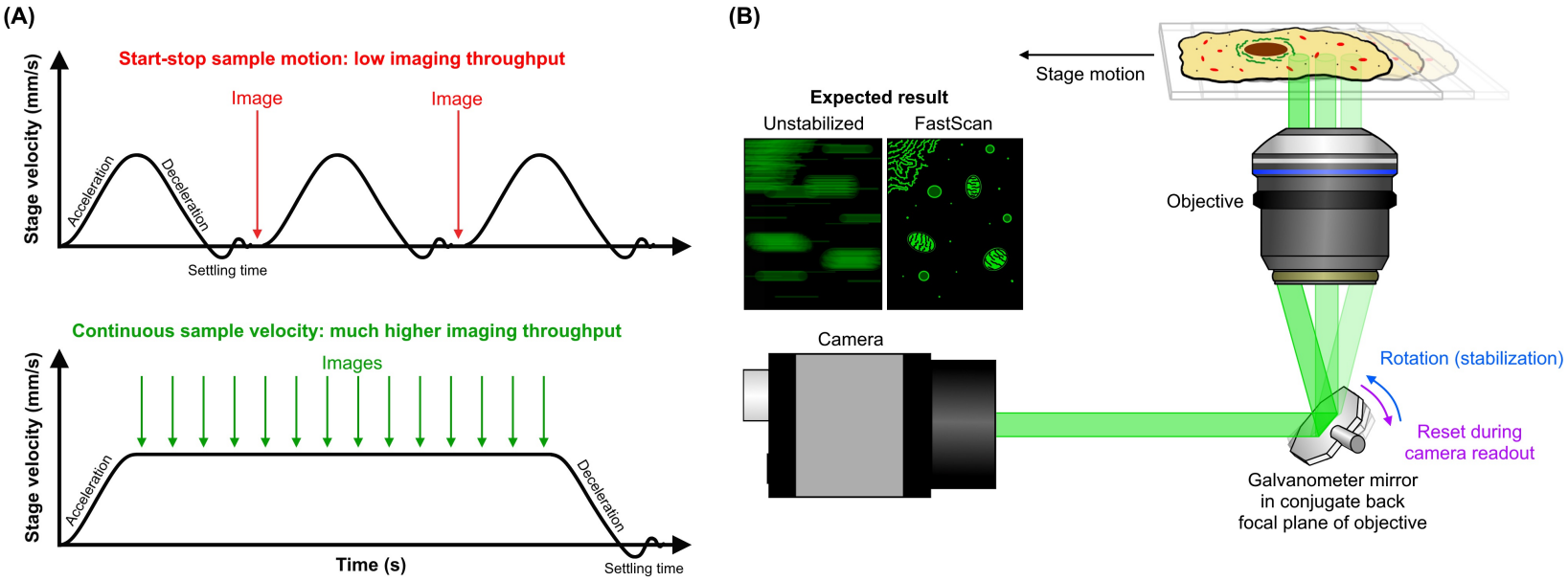
Conceptual illustration of the FastScan principle. **(A)** Illustration of the speedup achievable by avoiding ‘start-stop’ motion. **(B)** Schematic illustration of the use of a controllable mirror to compensate for sample motion.

A key concern was the minimization of distortions and aberrations. Because the sample is continuously moving during each image acquisition, a considerable portion of the detected photons is collected from regions close to the edge of the microscope FOV, where aberrations or distortions are usually more prevalent. Lateral distortion is especially problematic considering the lateral movement of the sample, which would manifest itself as point-spread function (PSF) broadening. To mitigate such effects, we developed an optimized optical layout using optical ray tracing. This validated that our mirror positioning minimized distortions and aberrations but also permitted the use of smaller and therefore faster galvo mirrors (Suppl. Fig. S4). We furthermore evaluated the performance of a broad variety of commercially available scan lenses, F-theta lenses, and achromatic doublet lenses, finding that triplets of the achromatic doublets AC508-500-A (Thorlabs, discontinued, but available through custom order) with a combined focal length of 166.6 mm outperformed all other tested lenses. We have found this particular lens to perform very reliably in a variety of optical layouts, especially when more than one are combined to achieve a shorter focal length, often outperforming commercial scan lenses.

The resulting optical design (Suppl. Figs. S5-S6) provides a theoretical diffraction-limited PSF (Strehl ratio >0.8, Suppl. Figs. S7-S8) for four commonly used emission wavelengths (450 nm, 520 nm, 590 nm, and 670 nm) over the entire maximal usable FOV of the objective (FN = 26.5 mm) with negligible chromatic aberration (Suppl. Fig. S9). The maximum lateral position shift is less than 135 nm for a 60× magnification objective, well within the diffraction-limit. However, this analysis does not account for any existing distortions present in other optical elements such as the objective and tube lens. If present, lateral distortions will manifest as a broadened PSF during FastScan imaging. Such distortions could be compensated by introducing additional optical elements but would need to be modelled on a setup-specific basis. Taken together, our analysis supports that the FastScan optical design is suitable for diffraction-limited tile-scanning.

We next constructed a prototype implementation of this idea using off-the-shelf components (Fig. 2A,D). Because we required realtime compensation of the sample motion, we also introduced a custom microcontroller that could coordinate the galvanometer position with the overall state of the measurement. This controller monitors the electrical signals that are output by the motorized stage whenever it has travelled a particular distance (down to every 100 nm in our instrument), as well as an additional signal that indicates the direction of movement. It also monitors an electrical signal from the camera that indicates when it is exposing as opposed to being inactive or reading out the image data. These signals are available for many or all microscope stages and cameras.

**Figure 2:**
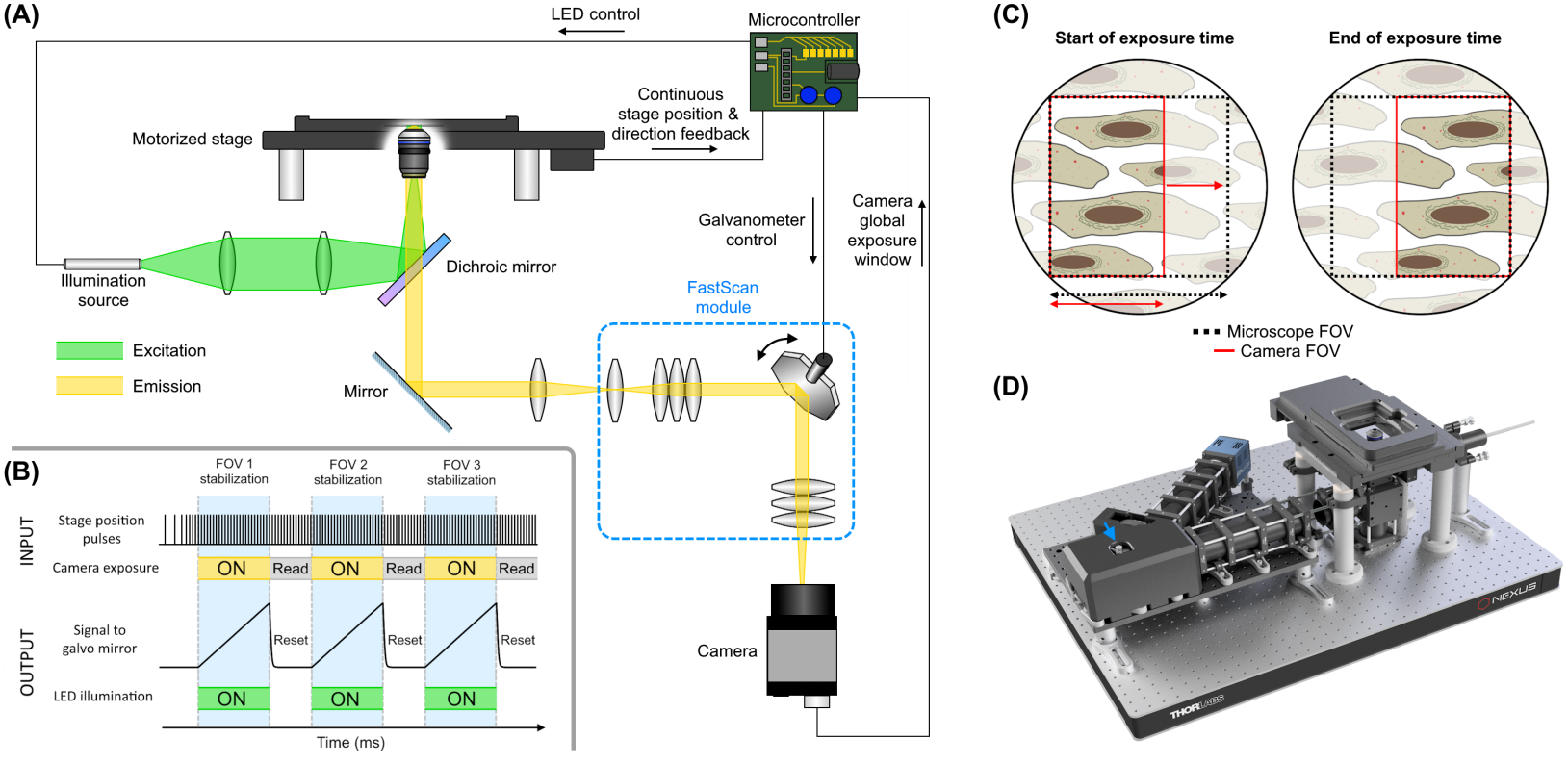
The FastScan device. **(A)** Schematic drawing of the optical path and core components. **(B)** Overview of the electrical control signals. Read = readout period. **(C)** Conceptual drawing of the camera and microscope fields of view during FastScan imaging. **(D)** CAD drawing of the setup. The blue arrow indicates the galvo mirror, enclosed in a dust cover.

The controller logic is shown in Figure 2B. When it detects the start of an exposure, the controller activates the illumination and starts monitoring the stage output. Whenever a stage signal is received, it adjusts the mirror position to correspond to the total distance the sample has travelled since the start of the exposure. When the camera exposure stops, the illumination is deactivated and the mirror rapidly returns to its original position, ready to start tracking the sample again when the next exposure starts. This process is then repeated for each full row of acquisitions across the sample. The controller also supports focus stabilization using three or more reference measurements taken at different positions on the sample, enabling the use of samples that were not entirely flat (Suppl. Fig. S10).

A key advantage of our FastScan design is that both the optical hardware and the controller are self-contained and can in principle be plugged into an existing microscope. Furthermore, no active communication between the measurement software and the controller is needed during an acquisition. Only a one-time setting of calibration parameters that relate the galvo mirror sweep to the stage motion is required. To some extent, our design is therefore ‘plug and play’, compatible with existing and new hardware and software.

In principle, the FastScan can be operated at any sample motion speed that is not too fast for either the motorized stage or the galvo mirror. In practice, however, one usually wishes to maximize the measurement throughput for a given per-image exposure duration. As we will derive in more detail below, the optimal motion speed is mainly determined by the desired camera exposure time and the relative size of the camera FOV compared to the FOV of the microscope (Figure 2C). To a first approximation, this optimal stage velocity is given by (FOV_mic_ − FOV_cam_)/*t*_exp_, where *t*_exp_ is the exposure time. We will discuss this in more detail in the theoretical models that follow.

### Experimental validation

We next applied the instrument to image a layer of HeLa cells stained with WGA-AlexaFluor488. We measured a given region on the sample using a completely stationary sample (Fig. 3A) as well as in continuous motion, with and without FastScan stabilization (Fig. 3B and C). The insets shown in Fig. 3D and E demonstrate that FastScan successfully eliminated the motion blur, providing a level of detail that is very similar to that observed when the sample is stationary. We also imaged a larger region of the sample using both the FastScan as well as a conventional start-stop tile scan using the Micro-Manager Multi-Dimensional Acquisition with default settings, which turned out to be 8.3× slower than the FastScan acquisition.

**Figure 3:**
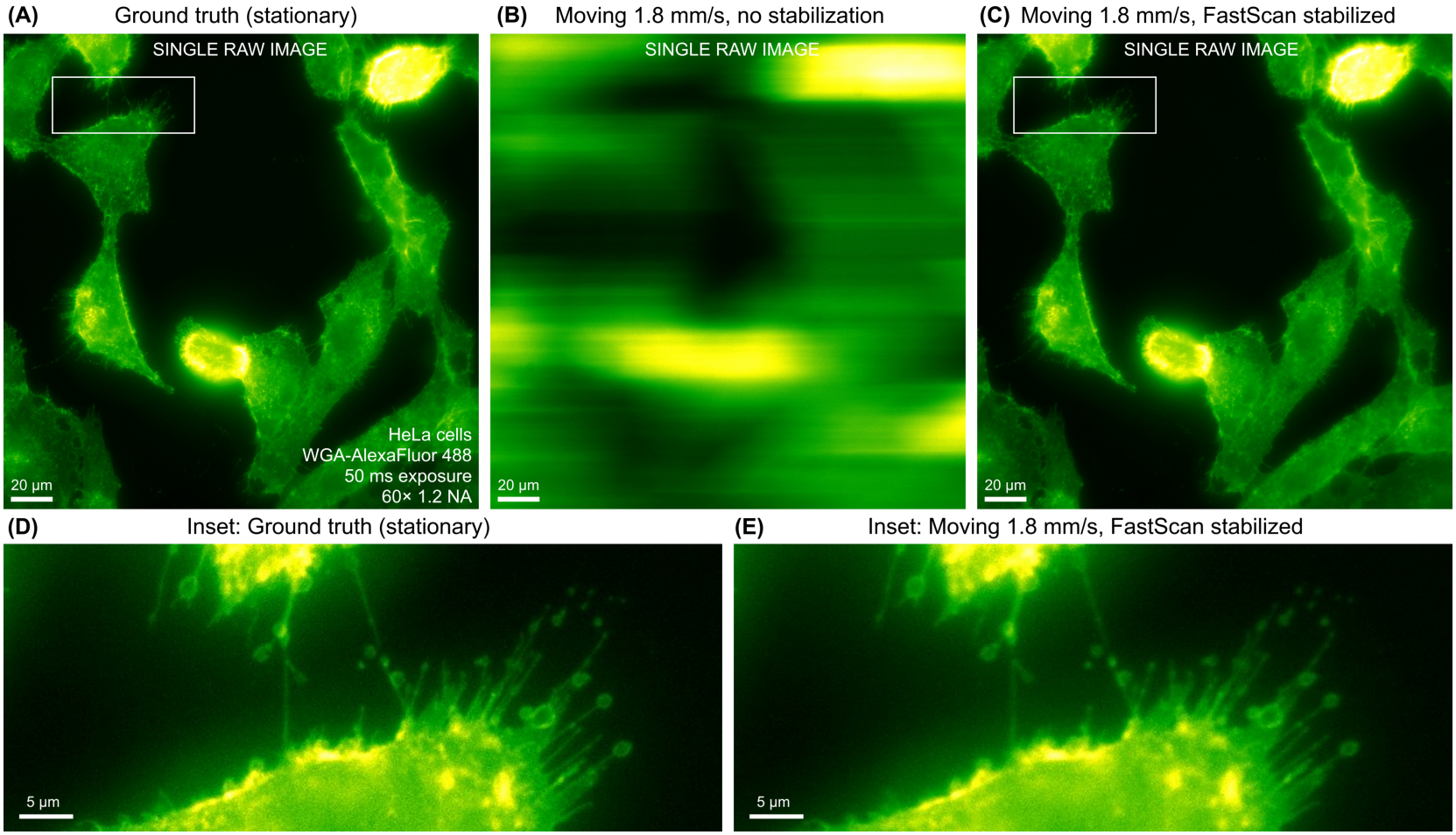
Comparison of tile scan, unstabilized FastScan, and FastScan imaging on a single cell layer of HeLa cells stained with WGA-Alexa Fluor 488. **(A)** Ground truth image of the stationary sample. **(B)** Image of the same region captured while moving the sample at 1.8 mm/s, without any optical stabilization. **(C)** Image of the same moving region but using FastScan stabilization. **(D)** and **(E)** Enlarged view of the regions shown with the white rectangles in (A) and (B).

When imaging fluorescent microspheres, we did observe PSF broadening that ranged from several nanometers to several micrometers in size depending on the particular stage and stage velocity used (Suppl. Fig. S11). This effect was particularly pronounced for a sample stage driven by stepper motors, with varying broadening between images, presumably indicating variations in the stepper motor performance. This effect was reduced by selecting stage velocities at which this effect is minimal. This broadening was largely eliminated when using a stage driven by linear electromagnetic drives, where we observed very little vibrations at velocities up to 7.5 mm/s (Suppl. Fig. S11) at which point we were limited by the maximum image acquisition rate of our camera. We quantified the overall broadening of the PSF at just 2–18% on average (Fig. S12). This performance should be more than sufficient for all but the most demanding of applications. Other technologies such as ultrasonic piezo stages could potentially attain a similar performance but were not explored in this study. To show the ‘worst case’ performance, all non-bead sample images in this paper were acquired using the stepper motor stage at stage velocities selected to show minimal distortions.

We then imaged a large sample consisting of a sagittal mouse brain section, immunostained for neuronal (NeuN) and glial (GFAP) cell markers and with a DAPI nuclear counterstain. We found that the entire tissue section of 16×8 mm could be acquired in just 10 min 58 s, incorporating three full FastScan passes each acquiring a single color. Using conventional tile scanning with the Micro-Manager Multi-Dimensional Acquisition with default settings, imaging this same sample in just a single pass was roughly six times slower, taking 63 min 05 s. The results (Fig. 4) demonstrate that, even at this speed, the FastScan technology can deliver sharp images that can be successfully stitched into an image covering the entire sample. The throughput of the FastScan measurement could furthermore have been improved by another factor of three by using multiple cameras, each detecting one of the labels, so that the full range of colors can be acquired simultaneously.

**Figure 4:**
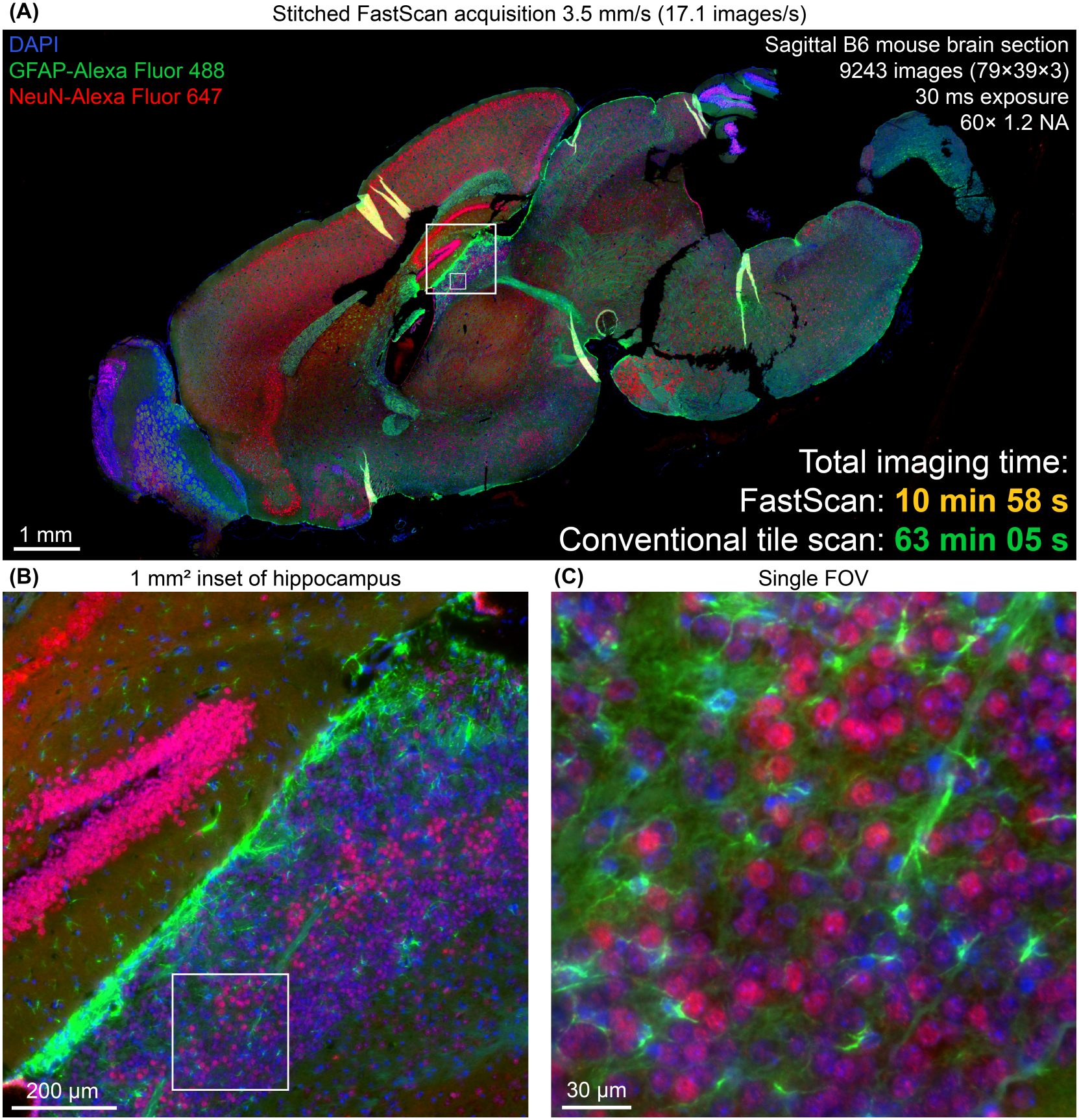
Multicolor FastScan acquisition of a sagittal mouse brain section. **(A)** Stitched image acquired using FastScan-stabilized tile scanning at 3.5 mm/s. **(B)** Zoom-in of the 1 mm × 1 mm region highlighted with the white rectangle in (A). **(C)** Zoom-in of the single FastScan field of view highlighted with the white rectangle in (B).

### Theoretical model of the FastScan performance

We next developed a detailed theoretical model of the FastScan performance in order to assess its applicability to a variety of imaging conditions. This model can predict the time required to image the full sample using both conventional ‘start-stop’ and FastScan-based imaging, given knowledge of the acquisition parameters and the performance of the microscope. We develop both a simplified, highly tractable model presented here, as well as a more detailed model presented in Suppl. Note 1 and Suppl. Fig. S14. Suppl. Fig. S13 demonstrates that the simplified model slightly underestimates the total imaging time in most situations, but that the calculated speedup is similar.

In deriving our model, we denote the width of the camera field of view (along the scan direction) as FOV_cam_. FOV_mic_ is the width of the largest square that fits within the field of view of the microscope. We assume that FOV_cam_ ≤ FOV_mic_ since otherwise part of the camera is unused.

The key goal of FastScan is to image a 2D region of the sample. Such a scan always consists of a fast and a slow axis, where the stage moves rapidly along the fast axis and occasionally steps along the slow axis. Accordingly, the number of image displacements is always much higher along the fast axis than along the slow axis: for the acquisition of a region consisting of *n*_*x*_ × *n*_*y*_ images, there are (*n*_*x*_ − 1)*n*_*y*_ steps taken along the fast axis and only (*n*_*y*_ − 1) along the slow axis. This offers an important simplification: we assume that, instead of acquiring a 2D region, we acquire a 1D ‘strip’ over the sample consisting of the same number of total images as would be required for the 2D imaging. This allows us to simplify our treatment and is asymptotically correct for large scans. The more detailed model in Suppl. Note 1 does not make these assumptions, but yields essentially the same insights.

We denote the length of this sample ‘strip’ as *l*_1D_, given by

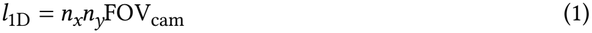

For conventional ‘start-stop’ tile scanning, the time taken to image one field of view t_conv_ is

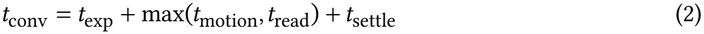

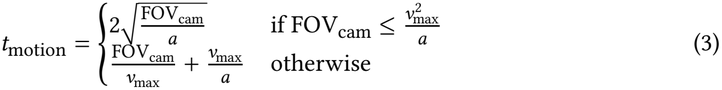

where *t*_exp_ is the camera exposure time, *t*_read_ is the camera readout time, *a* the acceleration (and deceleration) of the stage, *v*_max_ the maximum speed of the stage, and *t*_settle_ the stage settling time. The two cases for *t*_motion_ determine whether the stage needs to travel far enough to ramp up to its maximum velocity. We assumed that the sample motion begins as soon as the camera starts reading out.

The total measurement duration *t*_tot, conv_ is then simply

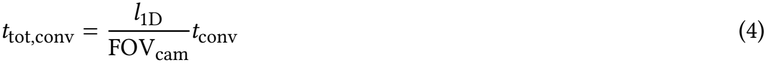

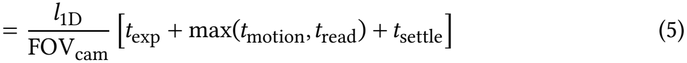

The overall throughput speed at which the sample is imaged, in units of distance per time, is therefore equal to FOV_cam_/*t*_conv_ for conventional ‘start-stop’ tile scanning.

For the FastScan, on the other hand, the essence is that the sample is in continuous motion during the imaging. Each image taken requires a certain exposure time as well as a reset time during which the camera is not exposing. This reset time is equal to the largest of the camera readout time and the galvo reset time, which is likely to be the readout time. We therefore use the parameter *t*_read_.

To enable fast continuous acquisitions, the stage needs to move the sample over a distance FOV_cam_ within a time *t*_exp_ + *t*_read_. Furthermore, if *t*_read_ is zero then the next region of the sample must be immediately available for imaging, meaning that it must lie within the microscope field of view. The maximum FOV_cam_ that allows this is FOV_mic_/2. If *t*_read_ > 0, however, then FOV_cam_ can be larger and still permit continuous imaging because the sample can be moved while the camera is reading out.

More rigorously, the total fraction of the time that the camera is reading out is equal to *t*_read_/(*t*_exp_+ *t*_read_). This is also the fraction of the camera field of view that can be moved out of FOV_mic_ by the time the next sample region to be imaged is fully in view. The largest FOV_cam_ that permits continuous acquisitions is therefore equal to

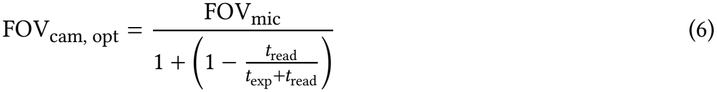

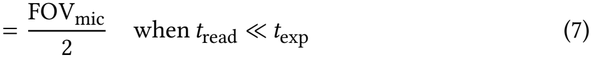

The denominator in equation (6) consists of two terms. The first term (the constant 1) reflects that the FOV of the microscope needs to fit the next region to be imaged, while the second, more complex term represents that it also needs to fit the region that has just been imaged, which may be partially moved out of the field of FOV_mic_ during the readout time.

The imaging speed *v* is then given by

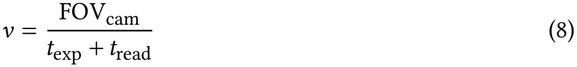

This equation assumes that FOV_cam_ ≤ FOV_cam, opt_. If FOV_cam_ is larger then the imaging is slowed down because the acquisition of the next image needs to wait for the next sample region to move into view. In such a case, the camera FOV should be cropped to the optimal size. The optimal imaging speed *v*_opt_ is therefore reached when FOV_cam_ = FOV_cam, opt_.

The time needed to measure the full area of the sample t_tot,FS_ is then equal to:

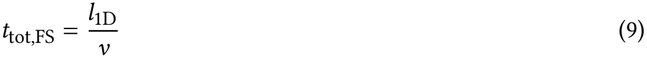

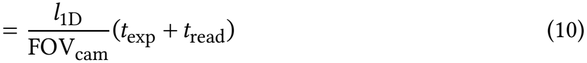

These models can be further expanded to multicolor imaging. For both conventional start-stop and FastScan tile scanning, simultaneous multicolor imaging can be achieved by using multiple cameras each dedicated to a different emission band. If this is not available, multicolor imaging can be implemented by acquiring multiple images in rapid succession at the same sample position. For both conventional tile scanning and FastScan imaging, this can be directly implemented by replacing *t*_exp_ with *n*_ch_*t*_exp_+(*n*_ch_−1)*t*_read_ in equations (5), (6), and (10), where *n*_ch_ is the number of channels per position. For conventional imaging, the required measurement duration then becomes:

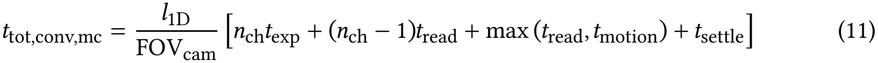

And for FastScan:

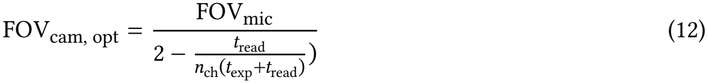

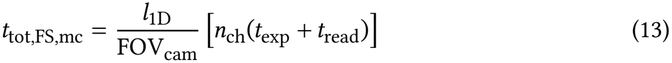

with FOV_cam_ ≤ FOV_cam, opt_, as before.

Equations (11) and (13) allow us to make a detailed comparison of the relative speed of FastScan imaging compared to conventional start-stop tile imaging. The relative speedup of the FastScan imaging is given by

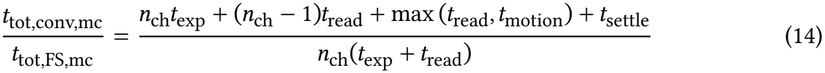

Figure 5 shows this speedup for different exposure times and stage and camera performance settings. We also detail this comparison for three representative tile scanning experiments, taking into account reasonable hardware parameters for the different instruments. Overall, we find that the attainable FastScan speedup ranges between 5 - 10 times for most typical experiments, with multi-channel experiments attaining a more modest, though still pronounced speedup.

**Figure 5:**
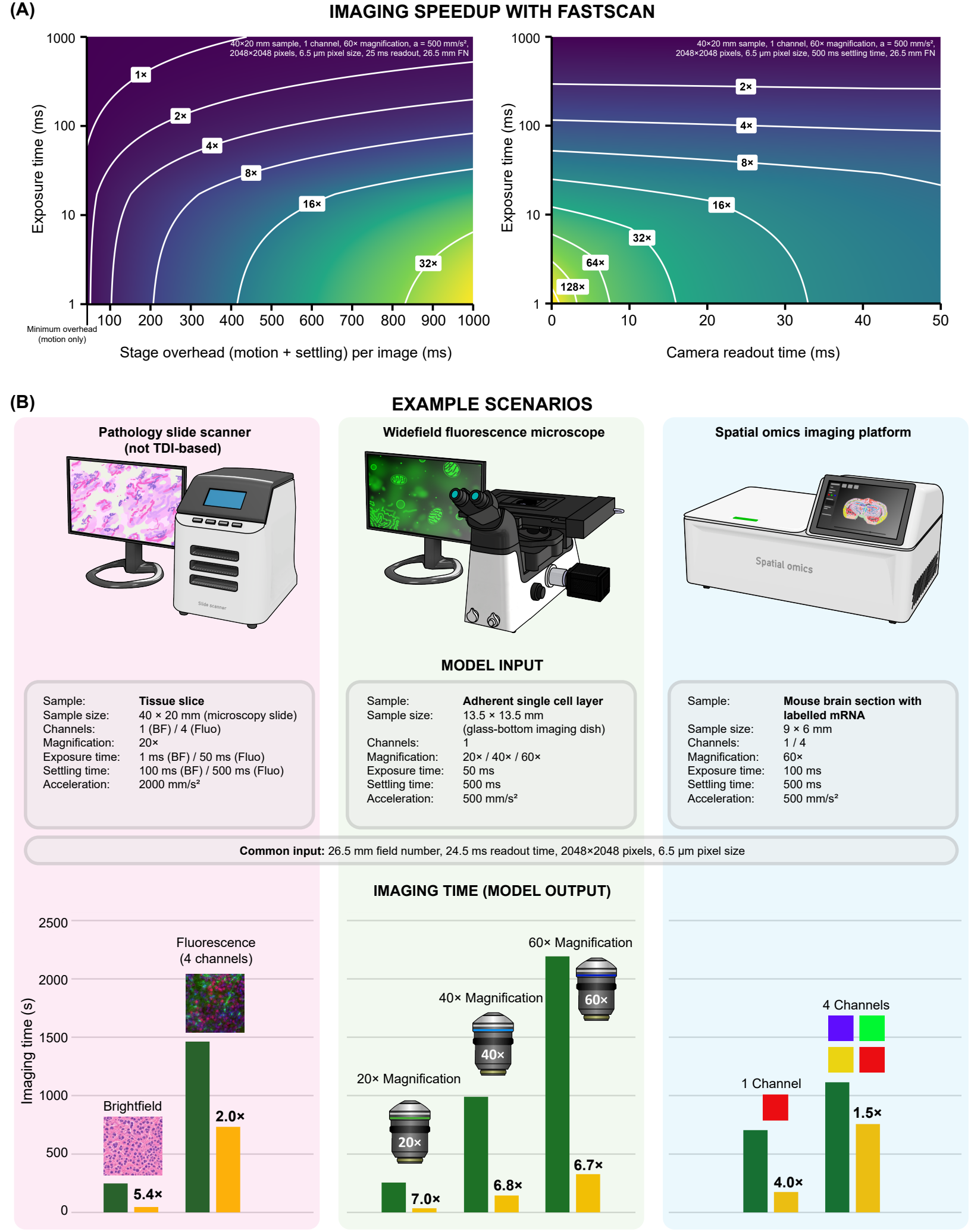
Imaging speedup of FastScan versus conventional tile scanning, as determined by our simplified theoretical model. **(A)** Expected speedup achievable for the given experimental settings. **(B)** Throughput increase for three representative hypothetical imaging experiments including the trend when varying key experimental parameters.

## Conclusions

We have developed the ‘FastScan’, a novel approach to increase the imaging throughput of 2D large-area imaging. We do so by introducing a compact optical device that can be readily integrated in new or existing instruments, introduces few or no optical distortions, and that integrates a real-time controller that automatically synchronizes the measurement based on inputs that are widely available for common cameras and microscope stages. We have demonstrated its performance on a range of samples including fluorescent microspheres, cell monolayers, and a tissue slice consisting of a mouse brain. By reducing the acquisition time of such experiments by a factor 5 to 10 or even more, the FastScan has the potential to substantially increase throughput in applications such as immunohistochemistry-based imaging, spatial omics, and large-scale phenotypic screening, where imaging time is frequently a practical bottleneck.

The performance of FastScan is supported by detailed models of its experimental capabilities. Overall, we found that the FastScan speedup is highly robust across a variety of different settings and techniques, involving both high and low-magnification imaging. Furthermore, the attainable spatial resolution is very close to that of conventional tile scanning. We did observe some PSF broadening caused by vibrations generated by the sample stage during motion, with possibly pronounced distortions when using stepper motor-driven stages at speeds approaching resonance conditions. This broadening can be strongly reduced or even avoided entirely using different motorization technologies.

Our current implementation uses the stabilizing galvo mirror only for stabilizing the emission path, but not to scan the illumination. This means that we must illuminate the entire region over which light can be collected at all times. The overall light dose applied to the sample could be reduced by illuminating the sample only over the region imaged on the camera. Such an improvement could in principle be integrated in a comparatively straightforward adaptation of the overall design, though we did not pursue this here.

In summary, we have introduced a new methodology to strongly speed up the imaging of extended samples, using a module that can be constructed using inexpensive off-the-shelf components and that can be integrated into new or existing microscopes. Due to its self-contained nature and compatibility with a broad range of microscopy techniques, we expect that the FastScan approach could be used to accelerate a broad range of imaging experiments, not only in research, but also in fields such as manufacturing and medical diagnostics.

## Materials and Methods

### Theoretical models

The code for the theoretical models that calculate the total imaging times for conventional start-stop and FastScan imaging (Fig. 5 and Suppl. Note. 1) was written in R version 4.3.3 (2024-02-29 ucrt), using RStudio 2023.12.1 Build 402. For the optical model, Ansys Zemax OpticStudio version 2025 R1.00 was used. The full description of the optical model is shown in Suppl. Figs. S5-S9. The R code and Zemax files will be deposited online upon final publication.

### FastScan module

The FastScan module itself (Fig. 2D) contains the galvo mirror (Cambridge Technology 6220H with mirror 6M2205S-S), seven lenses (Thorlabs, AC508-500-A) and a manually switchable long-pass emission filter wheel (Chroma, quad-band 89402m, or single-band ET434/32m, ET519/26m, ET595/33m, or ET697/60m, depending on the experiment). These optical components are held together in a 2-inch tube and cage system, mounted on a breadboard (Thorlabs).

The module was added to a custom widefield fluorescence microscope. The excitation path of this microscope, starting from the illumination source, consists of a 7-channel LED light engine (Bluebox Optics, Niji), a collimating lens (Nikon, C-HGFIB HG 100W Adapter), a focusing lens (Thorlabs, AC508-100-A-ML), a quad-band excitation filter (Chroma, 89402x), quad-band dichroic mirror (Chroma, 89402bs), upon which the excitation is reflected, and a 1.2 NA 60× water immersion objective (Olympus, UPlanSApo). The emission path after the objective consists of the same dichroic mirror, which transmits the emission, a broadband dielectric mirror (Thorlabs, BB2-E02), and a tube lens (Olympus SWTLU-C), that generates the image plane at which the FastScan module is positioned, or at which the camera would be located when used without the module. The stage of the widefield microscope is a motorized stepper motor stage (Märzhauser, SCAN IM 120 × 80) with a Z-piezo insert (Mad City Labs, Nano-ZL300M), although an electromagnetic stage (SmarAct, SOM-MS-180150M) was also used for comparison of the PSF. The camera, reattached to the end of the FastScan module, is an sCMOS (PCO, edge 4.2 LT USB). The camera pixel size is 6.5 µm, and the total magnification of the setup is 58.5×, so that the images are roughly Nyquist sampled for a diffraction-limited distance in the sample. A full CAD model of the setup (Fig. 2D will be deposited online upon final publication. For software control of the setup and imaging, Micro-Manager (version 2.0.3 20250829) was used. For the FastScan-specific functionalities, such as the S-shaped stage trajectory over a defined sample size, the continuous velocity scanning, calculation of the optimal velocity through the theoretical model, and coordinate saving during sample motion for subsequent stitching, a custom Micro-Manager plugin was written. The plugin and full code will be deposited online upon final publication. Details on the microcontroller are available upon reasonable request.

### Sample preparation

The cell sample (Fig. 3) was prepared by plating 200 000 HeLa cells (ATCC, CCL-2) in a 35 mm glass bottom dish with 2 mL of Dulbecco’s Modified Eagle Medium (Gibco, 31053-028). After 24 h, the cells were fixed for 30 min with 1 mL of 8% paraformaldehyde (Sigma-Aldrich, 441244), added directly to 1 mL of fresh medium. Cells were then washed 3× with DPBS buffer (Gibco, 14200-067), and stained for 15 min with 5 µL of 1 mg/mL of the membrane-staining dye Wheat Germ Agglutinin (WGA) Alexa Fluor 488 (Thermo Fisher, W11261) in 1 mL of DPBS. Finally the cells were again washed 3× with DPBS and 2 mL of DPBS was added for imaging.

Immunostaining was performed on brain sections (Fig. 4 and Suppl. Fig. S10) of 4-month-old C57BL/6J mice. Mice were euthanized by intraperitoneal injection of sodium pentobarbital (60 mg/kg; Dolethal, Vetoquinol) followed by transcardial perfusion with saline and 4% paraformaldehyde (PFA). Brains were subsequently dissected, fixed in 4% PFA overnight, dehydrated and embedded in paraffin. Sagittal paraffin brain sections (7 µm) were deparaffinized in xylene, followed by rehydration in a series of ethanol (100%, 70%, 50%) and permeabilization in PBS containing 0.5% Triton X-100. Following antigen retrieval using heated citrate buffer (20 min, 95 °C), sections were rinsed, blocked with donkey serum (1:5, Merck) for 2 hours and incubated overnight with primary antibodies for glial fibrillary acidic protein GFAP (1:2000; #Z0334, DAKO) and NeuN (1:750; MilliPore, MAB377). The next day, sections were incubated with the corresponding Alexa-conjugated secondary antibody for 2 hours. A nuclear counterstain was performed using 4′,6-diamidino-2-phenylindole (DAPI) on all sections and sections were mounted with mowiol.

The fluorescent microspheres (Suppl. Figs. S11-S12) were prepared by first sonicating the stock of microspheres (Thermo Fisher, TetraSpeck 0.1 µm, T7279) for 15 min and then diluting it 1:10 in Milli-Q water and pipetting 50 µL of this dilution on a plasma-cleaned cover slip. After drying at 4°C until all water had evaporated, the cover slip was mounted onto a microscope slide.

### FastScan imaging

The HeLa cell sample was imaged during continuous stage scanning at a velocity of 1.8 mm/s, at an exposure time of 50 ms and 100% power of the blue LED channel, using the ET519/26m emission filter, both with and without FastScan stabilization. A single FOV in the sample was then also imaged at the same settings while completely stationary as the ground truth.

For the comparison of vibrations of the two sample stages (Suppl. Fig. S11) the fluorescent microspheres were imaged while stationary and while moving at different velocities with FastScan stabilization. For a fair comparison, and to prevent the microsphere from travelling outside of the FOV during the camera exposure, the exposure time was lowered with increasing velocity when FastScan imaging, so that the microspheres were exposed and optically stabilized for a motion of 100 µm in each measurement. The illumination power of the Blue LED channel was adjusted so that there was always sufficient signal to localize the microspheres. For the emission filter, the ET519/26m was selected. Every microsphere shown was selected from the central region of an in-focus FOV with several hundred microspheres. Only microspheres with intermediate intensity were chosen, to prevent the possibility of an aggregate. The synchronization pulse distance was adjusted for each velocity to retain a constant pulse frequency of 10 kHz for the electromagnetic stage and 5 kHz for the stepper motor stage, as the pulses were not stable for the latter at 10 kHz, though we did not observe any difference in performance when the electromagnetic stage was also set to a 5 kHz pulse frequency.

For the PSF measurements with the electromagnetic stage (Suppl. Fig. S12), we fit 2D Gaussian curves to a single image of fluorescent microspheres. For this, the most in-focus image was selected from an 11×11 FOV tile scan where FOVs with a large amount of microsphere aggregates or too few microspheres (< a few hundred) were eliminated. The tile scan was performed using the default Micro-Manager Multi-Dimensional Acquisition for the stationary data, and then using FastScan tile scanning at different velocities. For the stationary measurement, the camera exposure was set to 100 ms and for the FastScan measurements, it was set to the appropriate value to reach the velocities of 1, 2, 3, 4, and 5 mm/s with the model described in Suppl. Note. 1. Illumination of the Blue, Green/Yellow, and Red channels was maximized at all times. For the emission filter, the ET519/26m, ET595/33m, and ET697/60m were used, respectively. PSF fitting was performed using the “Localizer - localization microscopy toolkit” extension for Igor Pro 9.05. Localization settings were kept at default except for “GLRT Insensitivity” and “Standard deviation of the PSF (pixels)”, which were varied for each image individually until as many microspheres as possible were localized, while visually ensuring that as little microsphere aggregates and false positives as possible were included. The fitted FWHM values were corrected for bead diameter using the approach described in Theer et al.^40^ The exact localization parameters for each image will be deposited online upon final publication.

The mouse brain section was imaged during continuous stage scanning at a velocity of 3.5 mm/s, at an exposure time of 30 ms, with the three channels acquired sequentially, i.e., three scans across the sample. The illumination power of the UV LED was set to 50% for DAPI, the Blue LED was set to 100% for Alexa Fluor 488 and the Red LED was set to 100% for Alexa Fluor 647, and the ET434/32m, ET519/26m, and ET697/60m emission filters were used, respectively. Since the sample was not perfectly flat, Z-focus compensation was used, whereby the position of the Z-piezo was varied over a range of 88.3 µm by the microcontroller during the scan, based on a fitted polynomial function from five focus reference measurements. Before stitching the images together, the individual FOVs were first corrected for uneven illumination, by creating an average image of all acquired images and then dividing each individual FOV by that average image. For the total image and the 1 mm^2^ inset, the data was first binned 8 times in X and Y. The single FOV was not binned. The code used for this processing is included in the custom Micro-Manager plugin described above. Images were then stitched together using TeraStitcher v1.10.18,^41^ using a search region of 8×8×1 voxels, a reliability threshold of 0.85, and sinusoidal blending. For visualisation, the pixel values of the DAPI channel images were scaled logarithmically, using the Fiji (version 1.54p) ‘Log…’ function.

For all acquisitions, the stage acceleration was set at 500 mm/s^2^, and the overlap between adjacent FOVs was set at 10%. All raw data will be deposited online upon final publication.

## Funding

This work received funding from the Research Foundation Flanders (FWO) under grants 1S55225N, 12A7225N, 1SHC824N, G010723N, and I009022N, from the KU Leuven under grants STG/22/059 and C14/22/088, from the Initiative d’Excellence of Université de Lille under grant WILL-CHAIRES22-001-DEEPSEE, and from the European Union’s European Innovation Council (EIC) Pathfinder Open Programme under grant CHEM-SCAN 101259077.

## Notes

### Competing Interest Statement

The authors have declared no competing interest.

