## Supplemental information for "FastScan: Optical stabilization for high-throughput tile scan imaging in optical microscopy"

| Motorized stage/microscopy system | Move distance (µm) | Settling precision*[1] (nm) | Stage overhead per frame (ms) | Source |
|---|---|---|---|---|
| MLS203 (Thorlabs) | - | 100<br>1000 | > 600<br>> 100 | Thorlabs, 2025 |
| MS-2000 (Applied Scientific Instrumentation) | 100 | 20<br>100<br>500 | ~ 800<br>~ 300<br>~ 175 | Applied Scientific Instrumentation, 2025 |
| MS30 (Renishaw plc), with PID control | 750-1000<br>1500-2000<br>3750-5000 | 200 | 975*[2]<br>955<br>995 | Lim & Yang, 2018 |
| MS30 (Renishaw plc), with MSC control | 750-1000<br>1500-2000<br>3750-5000 | 200 | 505<br>575<br>665 | Lim & Yang, 2018 |
| Nucleus Microscopy Platform (Zaber) | 4500*[3] | < 2500*[4] | ~ 400 | Fussell, 2022 |
| Operetta CLS High-Content Analysis System (Revvity) | 210<br>320<br>650 | < 97<br>< 148<br>< 300 | 584<br>585<br>626 | Own measurements*[5] |
| Scanning Stage SCAN IM 120 × 80 (Märzhäuser Wetzlar) | ~ 80 | 97.5 | 750 | Van den Eynde et al., 2023 |
| VHX-S650E (Keyence), with PID control | 2500-3400 | - | 1287 | Lim & Yang, 2018 |
| VHX-S650E (Keyence), with MSC control | 2500-3400 | - | 1542 | Lim & Yang, 2018 |
| Unspecified commercial microscopy XY-stage | 500 | 400 | ~ 1000 | Acher et al., 2023 |
| Unspecified commercial microscopy XY-stage | 300<br>4000 | 100 | ~ 700<br>~ 1055 | Acher et al., 2023 |
| Unspecified commercial microscopy XY-stage | 100 | ~ 100 | > 370 | Liu et al., 2011 |
| X-ADR-AE Series (Zaber), without input shaping | 1000 | ~ 500 | ~ 950 | Kerr, 2022 |
| X-ADR-AE Series (Zaber), with input shaping | 1000 | ~ 100 | ~ 220 | Kerr, 2022 |
| XWS-50 (Xeryon) | 100<br>1000<br>10000 | 200 | 150<br>225<br>450 | Xeryon, 2024 |
| XWS-250 (Xeryon) | 100<br>1000<br>10000 | 1000 | 150<br>225<br>450 | Xeryon, 2024 |
| XWS-1000 (Xeryon) | 100<br>1000<br>10000 | 4000 | 100<br>150<br>300 | Xeryon, 2024 |

*[1] Settling precision is here defined as the distance within which the full oscillation of the stage/sample must fall (i.e., in the case of an oscillation, 2× the amplitude).

*[2] All overhead times from Lim & Yang (2018) are average values derived from the given time consumption, FOV, and scan area in Table IV, and the exposure time of 5 ms.

*[3] Distance between two wells in a 384-well plate.

*[4] Extrapolated from a 5.86 µm pixel size and the magnification required to fit one well of a 384-well plate on the camera chip.

*[5] Measured at three different magnifications (63×, 40×, and 20×) as the total imaging time divided by the number of images, minus the exposure time of 20 ms, when imaging a square grid of FOVs large enough to cover one well of a 384-well plate (15×15, 9×9, and 5×5 FOVs, respectively). Displacements and settling precisions (assumed to be to within one pixel width) were extrapolated from FOV width, 0% overlap, and pixel size.

Xeryon. Specs XWS series: OEM motorized XY stage – 100 x 100 mm. Published online 2024.


**Table S1:** Overhead per image when tile-scanning for different motorized XY stages and microscopy systems, found in literature and commercial specifications. A range of different move distances and settling precisions is shown, representing systems with different magnifications. Note that these values are only indicative, as the overhead depends on multiple other factors such as software overhead, microscope stability, maximum stage acceleration, the velocity profile, and whether or not a linear encoder is used. Data from graphs were extracted using Automeris WebPlotDigitizer.

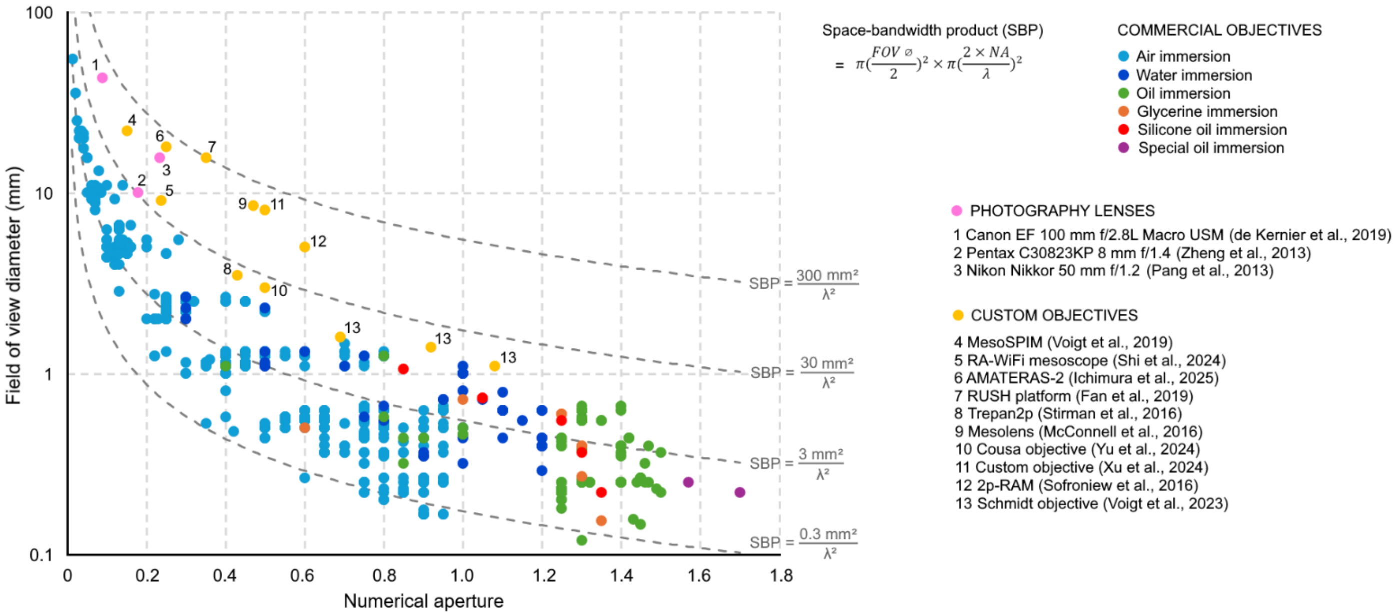


**Figure S1:** Field of view diameter versus numerical aperture for a selection of microscopy objectives. These two parameters determine the information throughput of an objective, typically expressed as the space-bandwidth product (SBP). The points without a number are an exhaustive set of all commercial single-immersion medium objectives being sold by Leica, Nikon, Olympus, Thorlabs, and Zeiss, for which specifications about the field number, numerical aperture, and magnification were publicly available on December $16^{th}$ 2025. Points with a number denote custom setups where either a photography lens was used as an objective (pink), or a custom-made objective was used (yellow). The grey lines indicate constant space-bandwidth products, with a tenfold increase between each successive line. Particularly noticeable is the fact that commercial objectives are largely limited to an SBP between approximately $(0.25\ mm^2)/\lambda^2$ and $(15\ mm^2)/\lambda^2$. Custom objectives or photography lenses often achieve a higher SBP, but are mostly limited to low or intermediate resolutions ($NA \leq 0.6$). The full dataset used to generate this plot will be deposited online upon final publication.

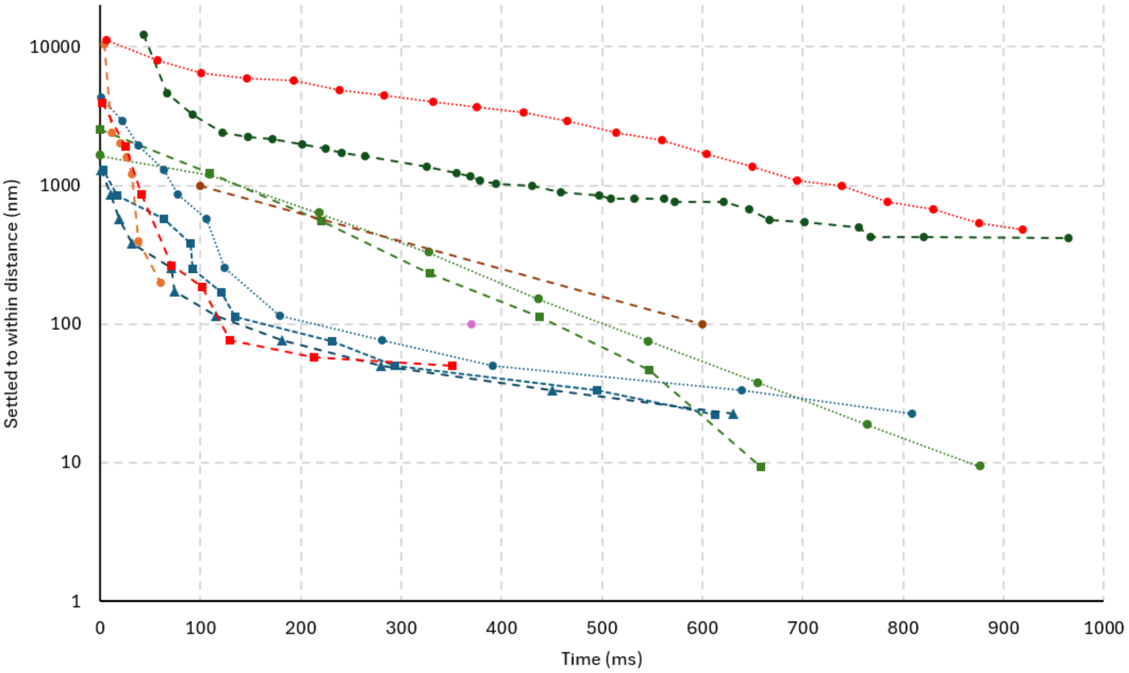


**LEGEND**

| Key | Motorized stage/ microscopy system | Move distance (µm) | Acceleration (mm/s²) | Source |
|---|---|---|---|---|
|  | MLS203 (Thorlabs) | - | - | Thorlabs, 2025 |
| 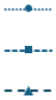 | MS-2000 (Applied Scientific Instrumentation) | 100 | 260<br>130<br>65 | Applied Scientific Instrumentation, 2025 |
|  | MS30 (Renishaw plc) | - | 500 | Lim & Yang, 2018 |
| 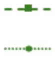 | Unspecified commercial microscopy XY-stage | 300<br>4000 | - | Acher et al., 2023 (Fig. 5b) |
|  | Unspecified commercial microscopy XY-stage | 500 | - | Acher et al., 2023 (Fig. 11b) |
|  | Unspecified commercial microscopy XY-stage | 100 | - | Liu et al., 2011 |
| 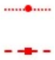 | X-ADR-AE Series (Zaber) | 1000 | Variable, without input shaping<br>Variable, with input shaping | Kerr (2022) |

Thorlabs. High-Speed, Low-Profile Motorized XY Scanning Stages. Specs. Retrieved online 2025.


**Figure S2:** Settling performance for different motorized XY stages found in literature and commercial specifications. The move distance executed prior to the settling and the acceleration are given where available. Data from graphs were extracted using Automeris WebPlotDigitizer. Only monotonically decreasing data points were included for visual clarity.

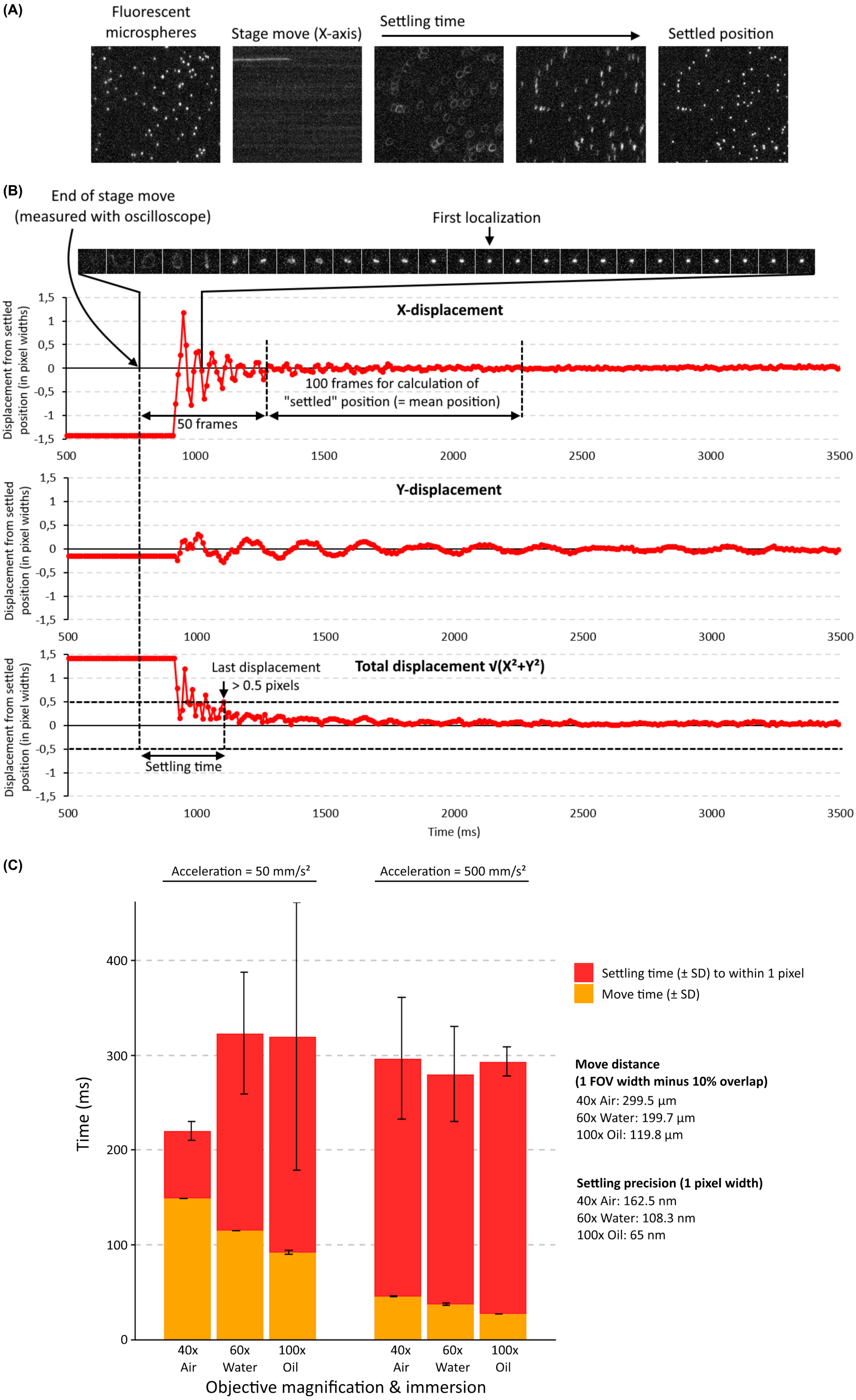

(A)
Fluorescent microspheres
Stage move (X-axis)
Settling time
Settled position
(B)
End of stage move (measured with oscilloscope)
First localization
X-displacement
Displacement from settled position (in pixel widths)
1,5
1
0,5
0
-0,5
-1
-1,5
50 frames
100 frames for calculation of "settled" position (= mean position)
500 1000 1500 2000 2500 3000 3500
Y-displacement
Displacement from settled position (in pixel widths)
1,5
1
0,5
0
-0,5
-1
-1,5
500 1000 1500 2000 2500 3000 3500
Total displacement $\sqrt{(X^2+Y^2)}$
Displacement from settled position (in pixel widths)
1,5
1
0,5
0
-0,5
-1
-1,5
Last displacement > 0.5 pixels
Settling time
500 1000 1500 2000 2500 3000 3500
Time (ms)
(C)
Acceleration = 50 $mm/s^2$
Acceleration = 500 $mm/s^2$
Time (ms)
400
300
200
100
0
40x Air
60x Water
100x Oil
40x Air
60x Water
100x Oil
Objective magnification & immersion
Settling time (± SD) to within 1 pixel
Move time (± SD)
Move distance (1 FOV width minus 10% overlap)
40x Air: 299.5 µm
60x Water: 199.7 µm
100x Oil: 119.8 µm
Settling precision (1 pixel width)
40x Air: 162.5 nm
60x Water: 108.3 nm
100x Oil: 65 nm

**Figure S3 (previous page):** Measured stage settling performance. **(A)** A sample of fluorescent microspheres was moved along the X-axis for a distance of one camera FOV width (minus 15% overlap), with continuous fast camera acquisitions in order to estimate the extent of movement. The settling time was determined as the time between the measured end of the stage move and the time of the last total displacement that was larger than half a pixel width. This was repeated using 40× air, 60× water, and 100× oil objectives (Olympus UPlanFLN 40× 0.75, UPlanSApo 60× 1.20 W, and UPlanFLN 100× 1.30 Oil, respectively), and at accelerations of 50 $mm/s^2$ and 500 $mm/s^2$, with the velocity being capped at 10 mm/s. All measurements were repeated for three different FOVs (n = 3), with each FOV containing approximately 50 microspheres. **(B)** Example calculation of the settling times. **(C)** Measured stage move times (± SD) and settling times (± SD) for the different objectives (magnifications) and accelerations.

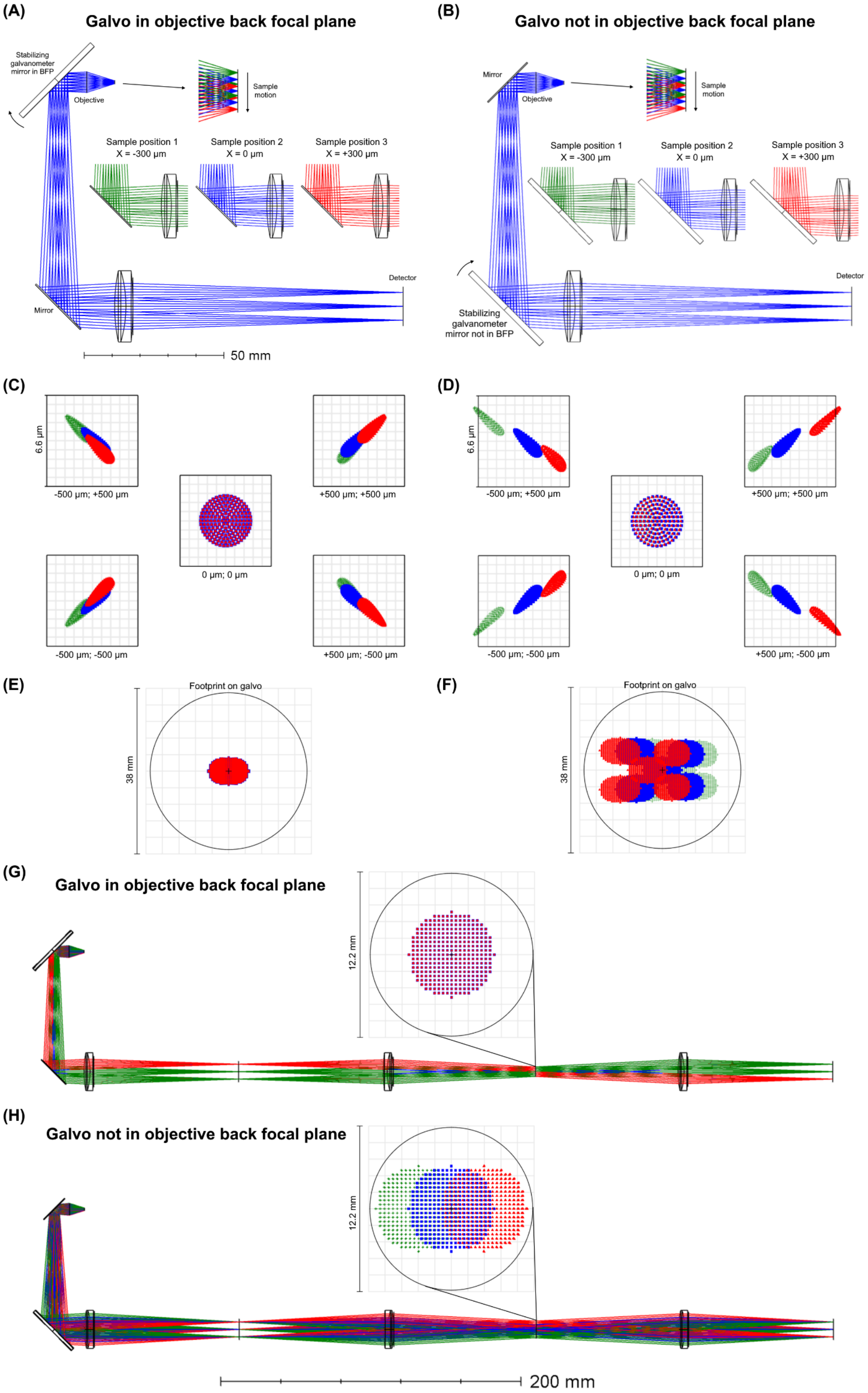


(A)
Galvo in objective back focal plane
Stabilizing galvanometer mirror in BFP
Objective
Sample motion
Sample position 1
X = -300 µm
Sample position 2
X = 0 µm
Sample position 3
X = +300 µm
Mirror
Detector
50 mm
(B)
Galvo not in objective back focal plane
Mirror
Objective
Sample motion
Sample position 1
X = -300 µm
Sample position 2
X = 0 µm
Sample position 3
X = +300 µm
Stabilizing galvanometer mirror not in BFP
Detector
(C)
6.6 µm
-500 µm; +500 µm
+500 µm; +500 µm
0 µm; 0 µm
-500 µm; -500 µm
+500 µm; -500 µm
(D)
6.6 µm
-500 µm; +500 µm
+500 µm; +500 µm
0 µm; 0 µm
-500 µm; -500 µm
+500 µm; -500 µm
(E)
Footprint on galvo
38 mm
(F)
Footprint on galvo
38 mm
(G)
Galvo in objective back focal plane
12.2 mm
(H)
Galvo not in objective back focal plane
12.2 mm
200 mm

**Figure S4 (previous page):** Optical raytracing analysis of the FastScan concept. **(A-B)** Raytracing of situations where the mirror is positioned in the back focal plane (A) and where it is located at a different position (B). The three different colors show simulated emitters at different x-positions in the sample, mimicking the effect of emitters moving through the field of view. **(C-D)** Spot diagrams showing how the emission from five different emitters, each located at a different position, appears on the camera when the sample is displaced as in panels (A-B) where the movement is compensated by the galvanometer mirror. Considerable displacement is evident in (D), which would manifest as PSF broadening. **(E)** and **(F)** show the footprint of the light beams on the galvo in (A) and (B), respectively, as an indicator for the required galvo size. This demonstrates that not positioning the galvo mirror in the BFP significantly increases the required surface area. **(G)** and **(H)** show a situation in which an additional 4f telescope (2× Thorlabs, AC-254-100-A) has been added between the last lens and the detector of (A) and (B), respectively. When the galvo is placed in the BFP, the image of the BFP (pupil) remains stationary during motion, and can thus be used for applications such as beam shaping or confocal scanning. When the galvo is placed away from the BFP, any subsequent pupils will move laterally during sample motion, preventing or strongly hindering such applications. The optical models shown here were made in Ansys Zemax OpticStudio 2025 R1.00. All rays shown are for a wavelength of 550 nm.

**(A)**

Aperture Type: Float By Stop Size

Apodization Type: Uniform

Clear Semi Diameter Margin Millimeters: 0,0

Clear Semi Diameter Margin % 0,0

Global Coordinate Reference Surface 41

- [x] Telecentric Object Space
- [ ] Afocal Image Space
- [ ] Iterate Solves When Updating
- [x] Fast Semi-Diameters
- [ ] Check GRIN Apertures

**(B)**

| | Comment | X (mm) | Y (mm) | Weight |
|---|---|---|---|---|
| 1 | | 0,000 | 0,000 | 1,000 |
| 2 | | -0,042 | 0,078 | 1,000 |
| 3 | | 0,042 | -0,078 | 1,000 |
| 4 | | 0,084 | 0,156 | 1,000 |
| 5 | | -0,084 | -0,156 | 1,000 |

**(C)**

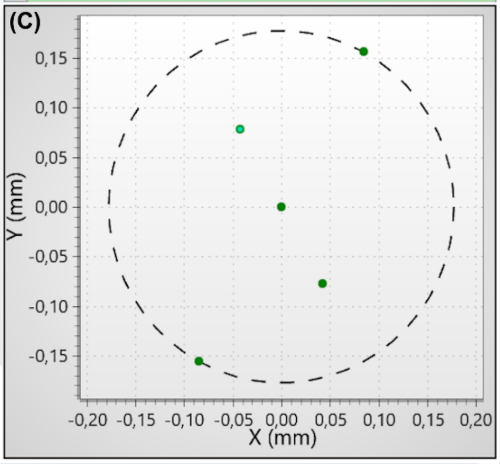



**(D)**

| | Active : 2/3 | | Config 1 | Config 2* | Config 3 |
|---|---|---|---|---|---|
| 1 | XFIE | 1 | -0,072 | 0,000 | 0,072 |
| 2 | XFIE | 2 | -0,114 | -0,042 | 0,030 |
| 3 | XFIE | 3 | -0,030 | 0,042 | 0,114 |
| 4 | XFIE | 4 | 0,013 | 0,084 | 0,156 |
| 5 | XFIE | 5 | -0,156 | -0,084 | -0,013 |
| 6 | PRAM | 24/4 | -0,713 | 0,000 | 0,713 P |

**(E)**

Wavelength 1 (0,520 um, Weight = 1,000)

- [x] Enable
- [x] Primary

Wavelength (µm): 0,520

Weight: 1,000

Wavelength 2 (0,450 um, Weight = 1,000)

- [x] Enable
- [ ] Primary

Wavelength (µm): 0,450

Weight: 1,000

Wavelength 3 (0,590 um, Weight = 1,000)

- [x] Enable
- [ ] Primary

Wavelength (µm): 0,590

Weight: 1,000

Wavelength 4 (0,670 um, Weight = 1,000)

- [x] Enable
- [ ] Primary

Wavelength (µm): 0,670

Weight: 1,000

**(F)**

| | Surface Type | | Comment | Radius | Thickness | Material | Coating | Clear Semi | Chip Zone | Mech Sen | Conic | TCE x 1E- | Par 1(unus | Par 2(unu | Par 3(unu | Par 4(unu | Par 5(unu | Par 6(unused) |
|---|---|---|---|---|---|---|---|---|---|---|---|---|---|---|---|---|---|---|
| 0 | OBJECT | Standard | | Infinity | 0,000 | | | 0,221 U | 0,000 | 0,221 | 0,000 | 0,000 | | | | | | |
| 1 | | Standard | | Infinity | 3,001 V | | | 0,178 | 0,000 | 0,178 | 0,000 | 0,000 | | | | | | |
| 2 | | Paraxial | Objective | | 0,000 | | | 3,778 | - | - | | 0,000 | 3,000 | 1 | | | | |
| 3 | | Standard | | Infinity | 3,000 | | | 3,778 | 0,000 | 3,778 | 0,000 | 0,000 | | | | | | |
| 4 | STOP (aper) | Standard | Objective BFP | Infinity | 180,000 | | | 3,600 U | 0,000 | 3,600 | 0,000 | 0,000 | | | | | | |
| 5 | | Paraxial | Tube lens | | 0,000 | | | 14,210 | - | - | | 0,000 | 180,000 | 1 | | | | |
| 6 | | Standard | | Infinity | 161,000 | | | 14,210 | 0,000 | 14,210 | 0,000 | 0,000 | | | | | | |
| 7 | (aper) | Standard | | 970,000 | 2,000 | SF2 | THORA | 25,400 U | 0,000 | 25,400 | 0,000 | - | | | | | | |
| 8 | (aper) | Standard | | 234,270 | 5,000 | N-BK7 | | 25,400 U | 0,000 | 25,400 | 0,000 | - | | | | | | |
| 9 | (aper) | Standard | AC508-500-A | -272,900 | 0,000 | | THORA | 25,400 U | 0,000 | 25,400 | 0,000 | 0,000 | | | | | | |
| 10 | | Standard | | Infinity | 174,966 S | | | 10,882 | 0,000 | 10,882 | 0,000 | 0,000 | | | | | | |
| 11 | (aper) | Standard | AC508-500-A | 272,900 | 5,000 | N-BK7 | THORA | 25,400 U | 0,000 | 25,400 | 0,000 | - | | | | | | |
| 12 | (aper) | Standard | | -234,270 | 2,000 | SF2 | | 25,400 U | 0,000 | 25,400 | 0,000 | - | | | | | | |
| 13 | (aper) | Standard | | -970,000 | 0,000 | | THORA | 25,400 U | 0,000 | 25,400 | 0,000 | 0,000 | | | | | | |
| 14 | | Standard | | Infinity | 0,587 | | | 10,170 | 0,000 | 10,170 | 0,000 | 0,000 | | | | | | |
| 15 | (aper) | Standard | AC508-500-A | 272,900 | 5,000 | N-BK7 | THORA | 25,400 U | 0,000 | 25,400 | 0,000 | - | | | | | | |
| 16 | (aper) | Standard | | -234,270 | 2,000 | SF2 | | 25,400 U | 0,000 | 25,400 | 0,000 | - | | | | | | |
| 17 | (aper) | Standard | | -970,000 | 0,000 | | THORA | 25,400 U | 0,000 | 25,400 | 0,000 | 0,000 | | | | | | |
| 18 | | Standard | | Infinity | 0,587 | | | 9,982 | 0,000 | 9,982 | 0,000 | 0,000 | | | | | | |
| 19 | (aper) | Standard | AC508-500-A | 272,900 | 5,000 | N-BK7 | THORA | 25,400 U | 0,000 | 25,400 | 0,000 | - | | | | | | |
| 20 | (aper) | Standard | | -234,270 | 2,000 | SF2 | | 25,400 U | 0,000 | 25,400 | 0,000 | - | | | | | | |
| 21 | (aper) | Standard | | -970,000 | 0,000 | | THORA | 25,400 U | 0,000 | 25,400 | 0,000 | 0,000 | | | | | | |
| 22 | | Standard | | Infinity | 102,637 | | | 9,692 | 0,000 | 9,692 | 0,000 | 0,000 | | | | | | |
| 23 | | Coordinate Break | | | 0,000 | - | | 0,000 | - | - | | - | 0,000 | 0,000 | 0,000 | 20,000 | 0,000 | 0 |
| 24 | | Coordinate Break | Element Tilt | | 0,000 | - | | 0,000 | - | - | | - | 0,000 | 0,000 | 0,000 | 0,000 | 0,000 | 0 |
| 25 | (aper) | Standard | Galvo | Infinity | 0,000 | MIRROR | | 7,500 U | 0,000 | 7,500 | 0,000 | 0,000 | | | | | | |
| 26 | | Coordinate Break | Element Tilt:return | | 0,000 | - | | 0,000 | - | - | | - | 0,000 P | 0,000 P | 0,000 P | 0,000 P | 0,000 P | 1 |
| 27 | | Coordinate Break | | | -0,000 | - | | 0,000 | - | - | | - | 0,000 | 0,000 | -0,000 | 20,000 P | 0,000 | 0 |
| 28 | | Standard | | Infinity | -220,045 | | | 3,574 | 0,000 | 3,574 | 0,000 | 0,000 | | | | | | |
| 29 | (aper) | Standard | AC508-500-A | -272,900 | -5,000 | N-BK7 | THORA | 25,400 U | 0,000 | 25,400 | 0,000 | - | | | | | | |
| 30 | (aper) | Standard | | 234,270 | -2,000 | SF2 | | 25,400 U | 0,000 | 25,400 | 0,000 | - | | | | | | |
| 31 | (aper) | Standard | | 970,000 | -0,000 | | THORA | 25,400 U | 0,000 | 25,400 | 0,000 | 0,000 | | | | | | |
| 32 | | Standard | | Infinity | -0,587 | | | 17,294 | 0,000 | 17,294 | 0,000 | 0,000 | | | | | | |
| 33 | (aper) | Standard | AC508-500-A | -272,900 | -5,000 | N-BK7 | THORA | 25,400 U | 0,000 | 25,400 | 0,000 | - | | | | | | |
| 34 | (aper) | Standard | | 234,270 | -2,000 | SF2 | | 25,400 U | 0,000 | 25,400 | 0,000 | - | | | | | | |
| 35 | (aper) | Standard | | 970,000 | -0,000 | | THORA | 25,400 U | 0,000 | 25,400 | 0,000 | 0,000 | | | | | | |
| 36 | | Standard | | Infinity | -0,587 | | | 17,313 | 0,000 | 17,313 | 0,000 | 0,000 | | | | | | |
| 37 | (aper) | Standard | AC508-500-A | -272,900 | -5,000 | N-BK7 | THORA | 25,400 U | 0,000 | 25,400 | 0,000 | - | | | | | | |
| 38 | (aper) | Standard | | 234,270 | -2,000 | SF2 | | 25,400 U | 0,000 | 25,400 | 0,000 | - | | | | | | |
| 39 | (aper) | Standard | | 970,000 | -0,000 | | THORA | 25,400 U | 0,000 | 25,400 | 0,000 | 0,000 | | | | | | |
| 40 | | Standard | | Infinity | -159,716 | | | 17,149 | 0,000 | 17,149 | 0,000 | 0,000 | | | | | | |
| 41 | IMAGE | Standard | | Infinity | - | | | 10,369 | 0,000 | 10,369 | 0,000 | 0,000 | | | | | | |

**Figure S5 (previous page):** Setup for the optical ray-tracing model of the emission path in the FastScan module in Ansys Zemax OpticStudio 2025 R1.00. **(A)** Aperture settings, defining how the rays depart at the sample. The system was modelled to match our 60× 1.2 NA water immersion objective, with a back focal plane size of 7.2 mm. **(B)** and **(C)** Field data, defining the points in the sample from which the rays to be modelled depart. One point was chosen in the middle, two in the upper right and bottom left corners of the maximal usable objective FOV (taking into account the reduced width along the scanning axis because of the required sample motion), and two points halfway towards the upper left and bottom right corners. **(D)** Multi-configuration editor, defining the motion of the sample. Config 1, 2, and 3 define the beginning (off-axis), middle (on-axis), and end (off-axis) of the sample motion, respectively. XFIE 1 through 5 are the X-positions of the five fields defined in (B) and (C). PRAM defines the changing angle of the galvanometer mirror required for stabilization of the image. The displacements between the different configs are 72 μm for a total motion of 144 μm (the maximal possible sample motion that allows two FOVs to fit in the objective FOV with an overlap of 15%). **(E)** Four emission wavelengths for which the optical model will be evaluated. **(F)** Lens data, showing all surfaces and distances, starting from the sample, and ending at the detector. The objective ($f = 3$ mm) and tube lens ($f = 180$ mm, for a 60× magnification), were modelled as paraxial lenses, since optical models are typically not publicly available for commercial objectives.

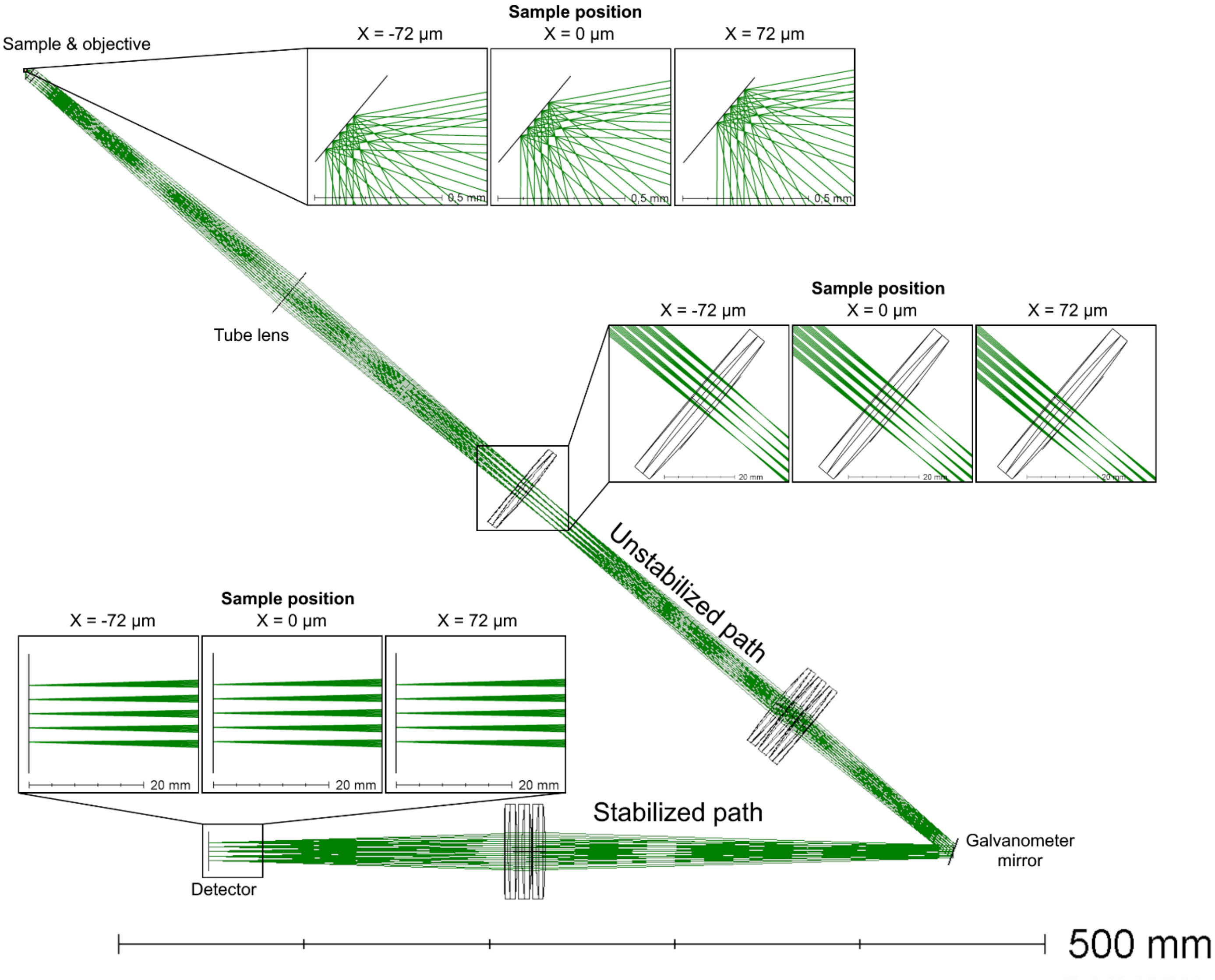



**Figure S6:** Optical layout of the emission path in the FastScan module, as seen from above. The design uses only off-the-shelf achromatic doublet lenses (Thorlabs, AC508-500-A). It consists of two triplets of achromatic doublets (“scan lenses”), one before and one after the scanner, all oriented in the same direction along the direction of light propagation, plus a single achromatic doublet of the same type positioned near the intermediate image plane, oriented in the opposite direction (“field lens”). Black lines represent lenses or surfaces such as the detector, galvanometer mirror, back focal plane. The green lines represent rays departing from the five different points (fields) in the sample and ending at the detector (see Suppl. Fig. S4B and C). The insets demonstrate the maximal 144 µm motion of the sample (see Suppl. Fig. S4D) during a single image acquisition, with left, middle, and right each time representing the beginning (off-axis), middle (on-axis), and end (off-axis) of the sample move. In the real setup, an additional 90° mirror (not shown here) is present between tube lens and objective so that the objective is upright. The rays shown here are for wavelength 520 nm.

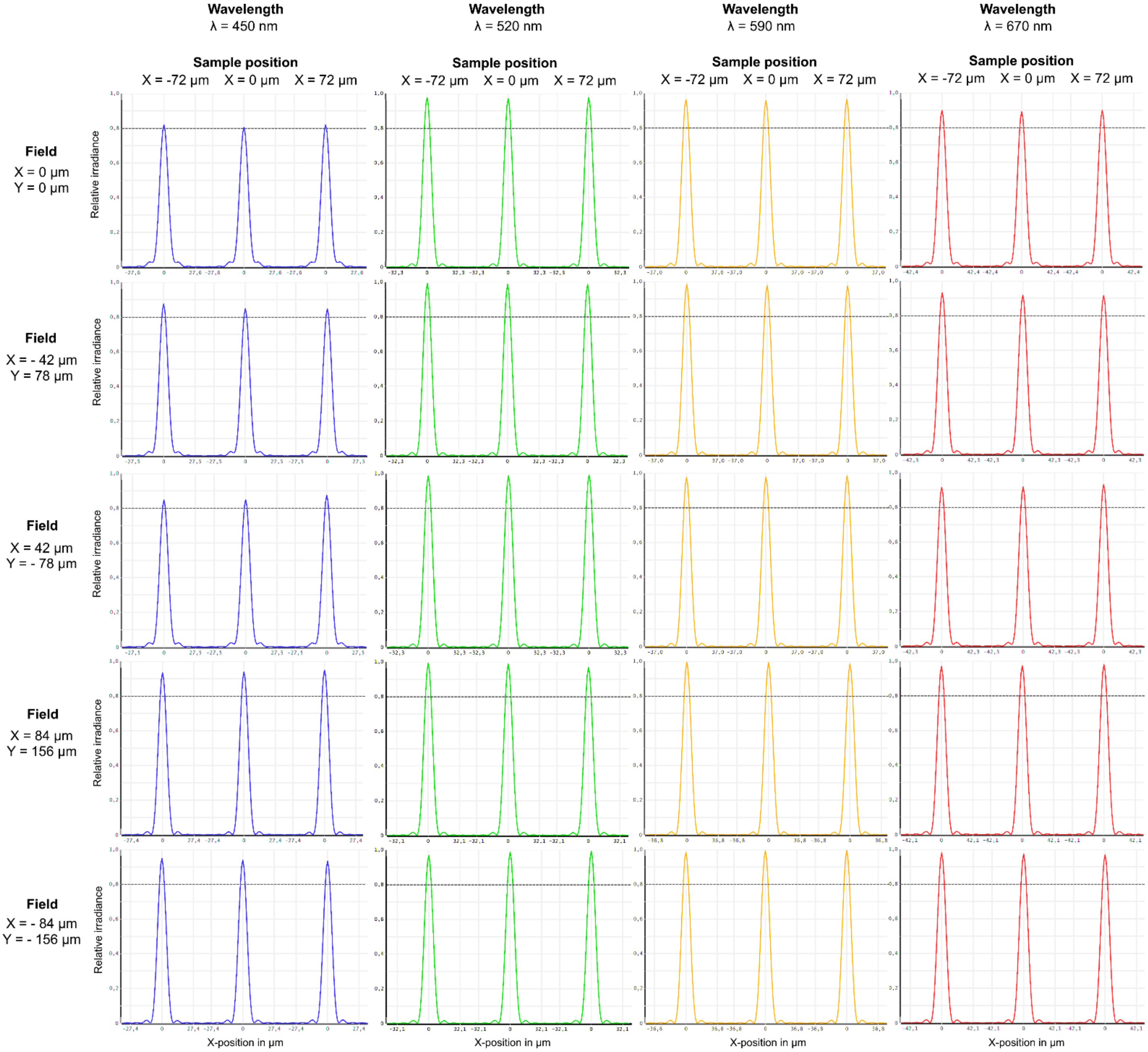



**Figure S7:** Fast Fourier Transform Point Spread Function (FFT PSF) cross sections of the modelled FastScan module, for the tested fields (see Suppl. Fig. S4B and C), sample positions (see Suppl. Fig. S4D), and wavelengths (see Suppl. Fig. S4E). All central peaks in relative irradiance (Strehl ratio) are higher than the widely accepted 0.8 threshold, indicating a theoretical “diffraction-limited” performance of the FastScan module across the entire FOV, during the entire 144 µm sample motion, for the four different emission wavelengths tested. All results shown here are from the same sample plane, i.e., without refocusing between different wavelengths. The dotted line indicates the 0.8 threshold.

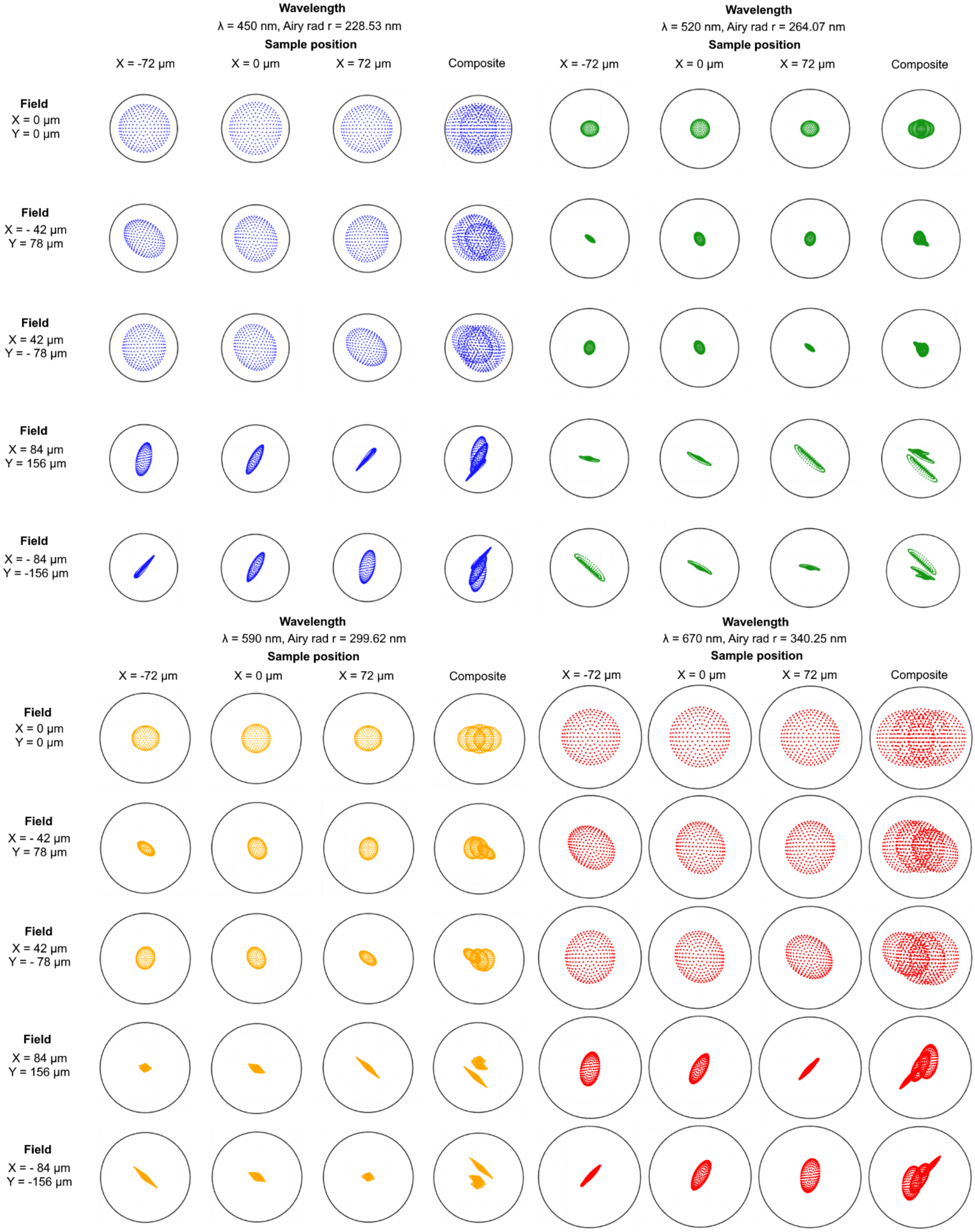



**Figure S8:** Spot diagrams of the modelled FastScan module, showing shape and size of the spots in the image plane formed by light originating from points in the sample plane, traced geometrically (i.e., without accounting for diffraction). Spots are shown for the tested fields (see Suppl. Fig. S4B and C), sample positions (see Suppl. Fig. S4D), and wavelengths (see Suppl. Fig. S4E). The composite spots for all three sample positions at once are also shown, as a proxy for the final spot size integrated over the entire image exposure time. These composite spot diagrams demonstrate the displacement of the spots in the image due to the changing distortion field during sample motion. All individual spots, as well as the composite spots, fall within the Airy disk (black circle, see the Airy radius value above each diagram for scale), indicating a “diffraction-limited” performance, as generally accepted. All results shown here are from the same sample plane, i.e., without refocusing between different wavelengths.

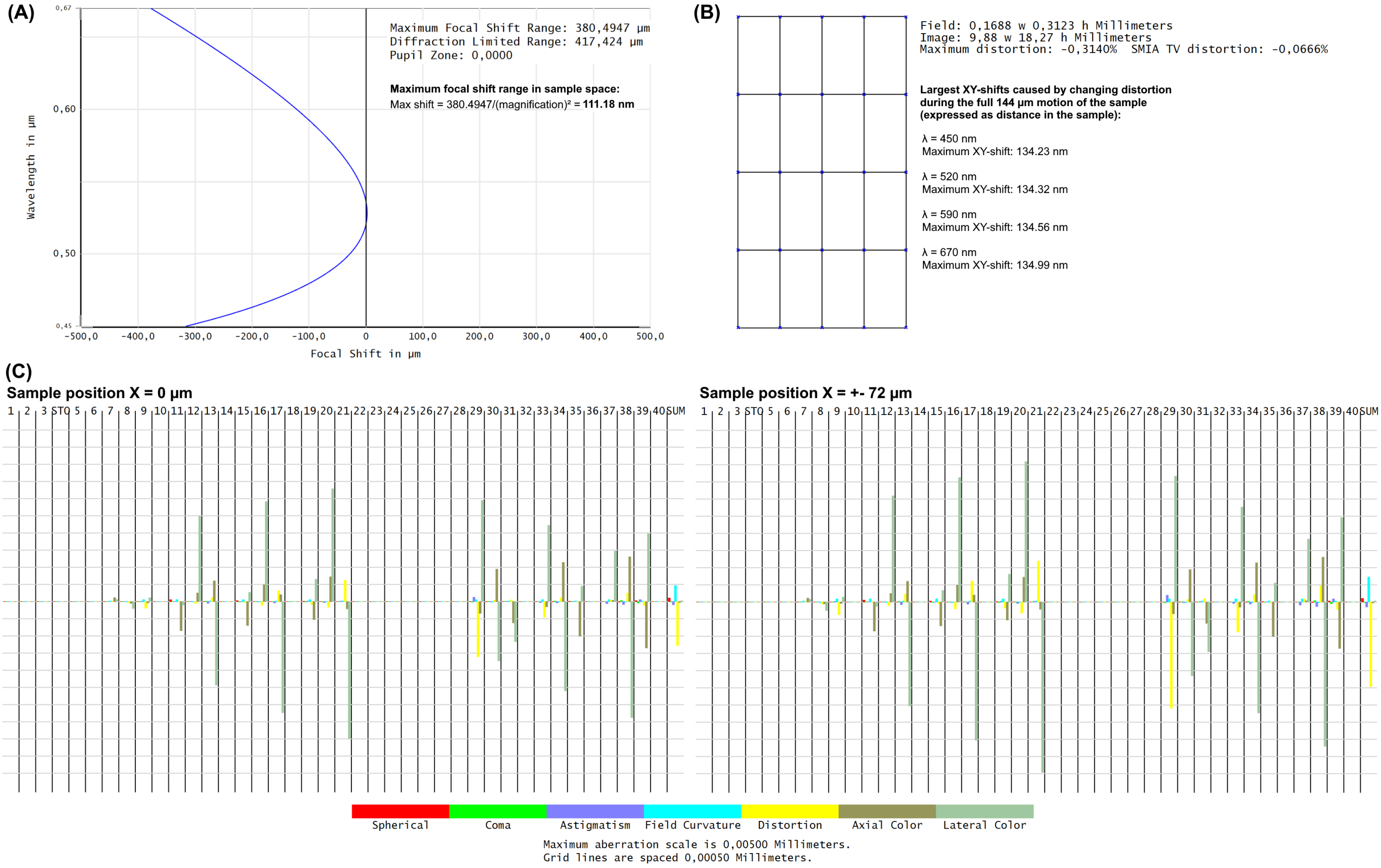


**Figure S9:** Aberrations and distortions. **(A)** Axial focal shift (blue line) as a function of wavelength. The maximal focal shift in the tested wavelength range of 450 – 670 nm is below the diffraction-limited range, with a value of 111.18 nm in sample space. **(B)** Lateral distortion. Blue crosses indicate where the chief rays originating from the corners of the black grid in the sample end up in the image plane, and are thus an indication for lateral distortion in the optical path. The size and shape of the grid were set to match the maximum usable FOV as defined in Suppl. Fig. S4B. For each wavelength, the largest XY-shifts caused by the sample motion are given. These were calculated as the largest difference in absolute XY-position between the three sample position configurations defined in Suppl. Fig. S4D. **(C)** Seidel diagram, showing the relative contributions of different types of optical aberrations and distortions, for each individual surface defined in Suppl. Fig. S4F, as well as the sum of all surfaces, representing the optical aberrations and distortions present in the images. The left panel shows the diagram for the middle of the sample motion during a FastScan cycle (on-axis position), while the right panel shows the diagram for the beginning and end of the sample motion (off-axis position).

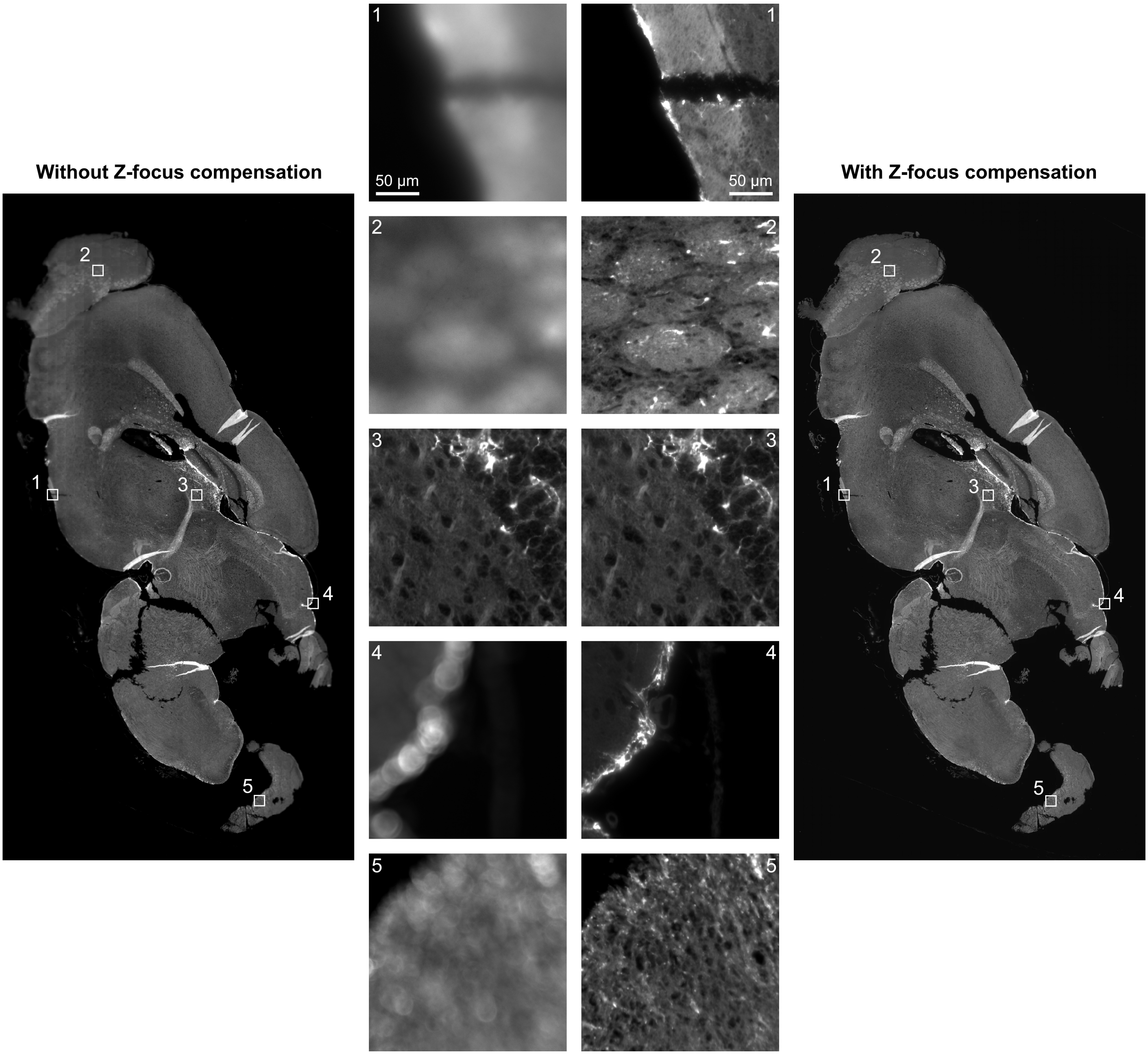


**Figure S10:** The mouse brain sample from main Figure 4 imaged with FastScan tile scanning at 3.5 mm/s, without focus stabilization (left) and with focus stabilization (right). The sample was prepared as described in the M&M section. Without Z-focus compensation, the image represents a perfectly flat plane through the sample. With Z-focus compensation, the Z-piezo matches the best focus based on a fitted polynomial. In this particular case, the Z-position varied over a range of 79.1 µm during the scan.

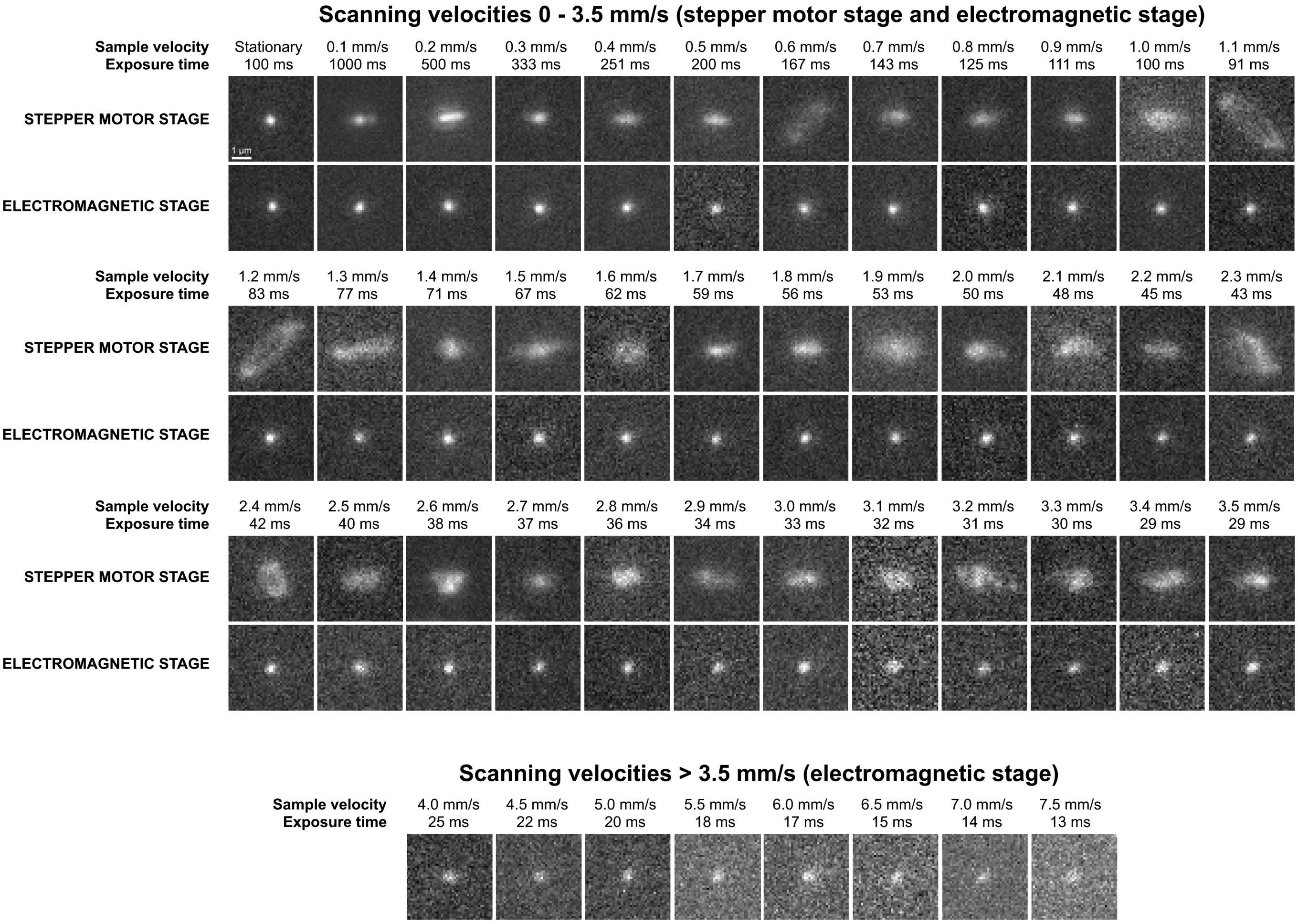


**Figure S11:** Comparison of vibrations generated by a stepper motor stage and an electromagnetic stage during motion at different velocities. The vibrations are visualized as the PSF of a 100 nm fluorescent microsphere (Thermo Fisher, TetraSpeck 0.1 µm, 505/515 nm, T7279). Exposure time was varied so that each of the moving microspheres was stabilized for a motion of 100 µm. Sample preparation and imaging protocol are described in the M&M section. For velocities above 3.5 mm/s, no measurements are shown for the stepper motor stage, as at that point the image quality has degraded so far as to prevent imaging for most applications. The scale bar in the upper left panel applies equally to all images.

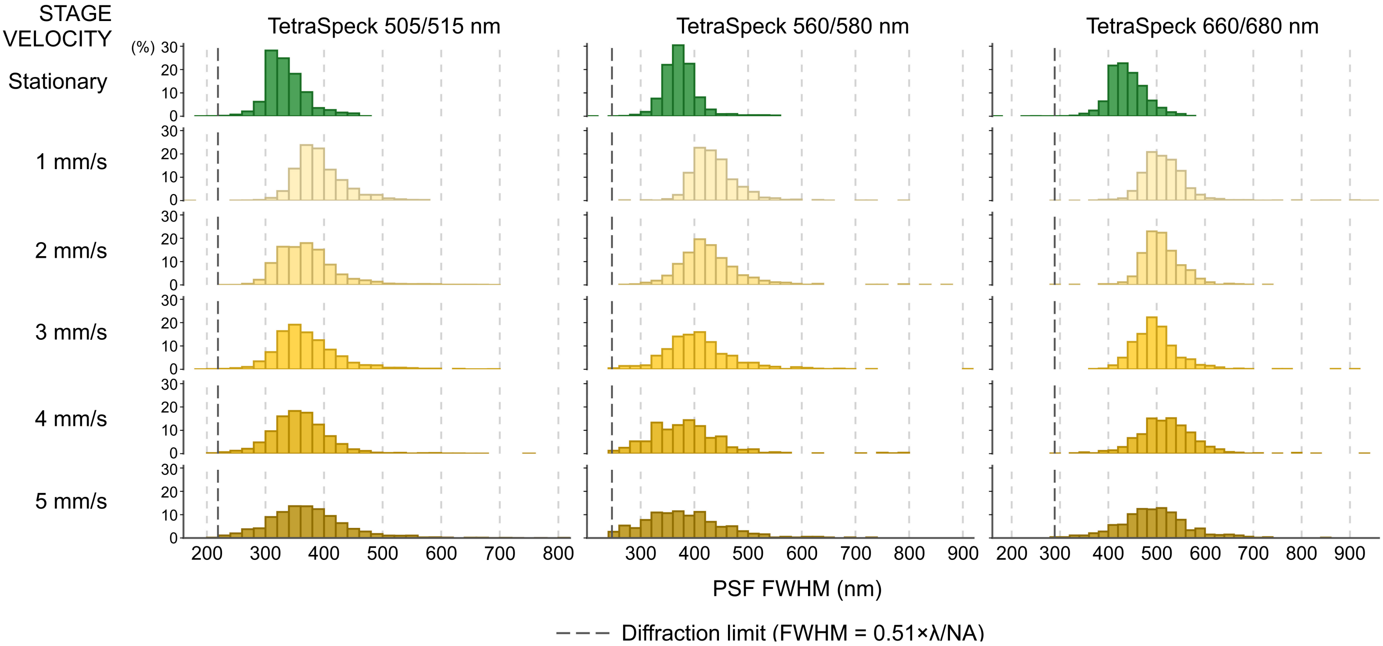


**Figure S12:** Measured resolution (PSF FWHM) of FastScan tile scanning at different velocities with the electromagnetic stage, compared to conventional tile scanning, for three different wavelengths. The data shown are the FWHM values of 2D Gaussian curves fitted onto 100 nm TetraSpeck microspheres, after correction for bead diameter as described in the Materials and Methods section.

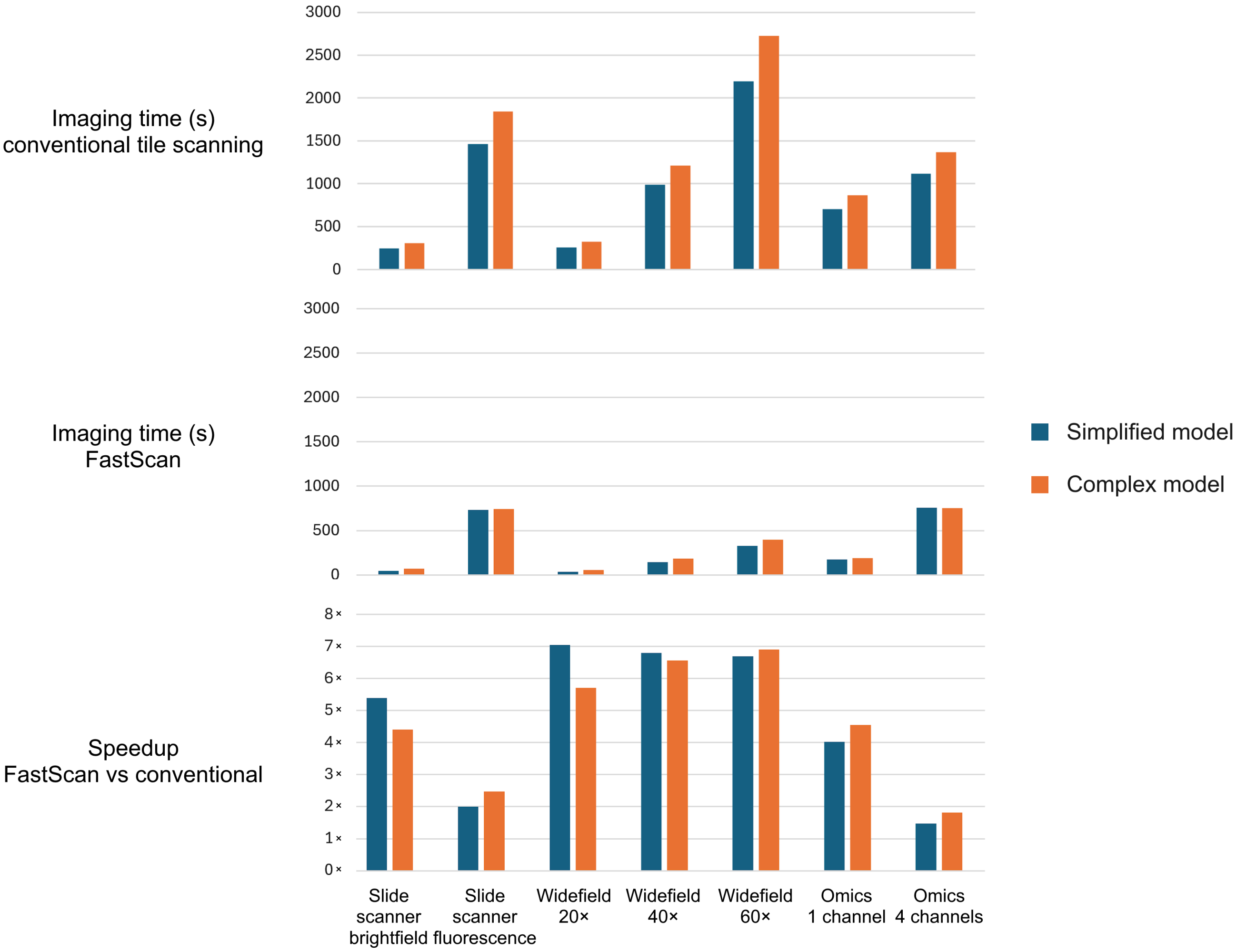


**Figure S13:** Comparison of the two theoretical models developed to determine imaging throughput using conventional and FastScan imaging. The total imaging times and relative speedup are shown for the seven example scenarios presented in the main text Figure 5. The simplified model is the one presented in the main manuscript, and the complex model is the one presented below in Supplementary Note 1. The simplified model slightly underestimates the total imaging time in most situations, but the calculated speedup is similar between the two models.

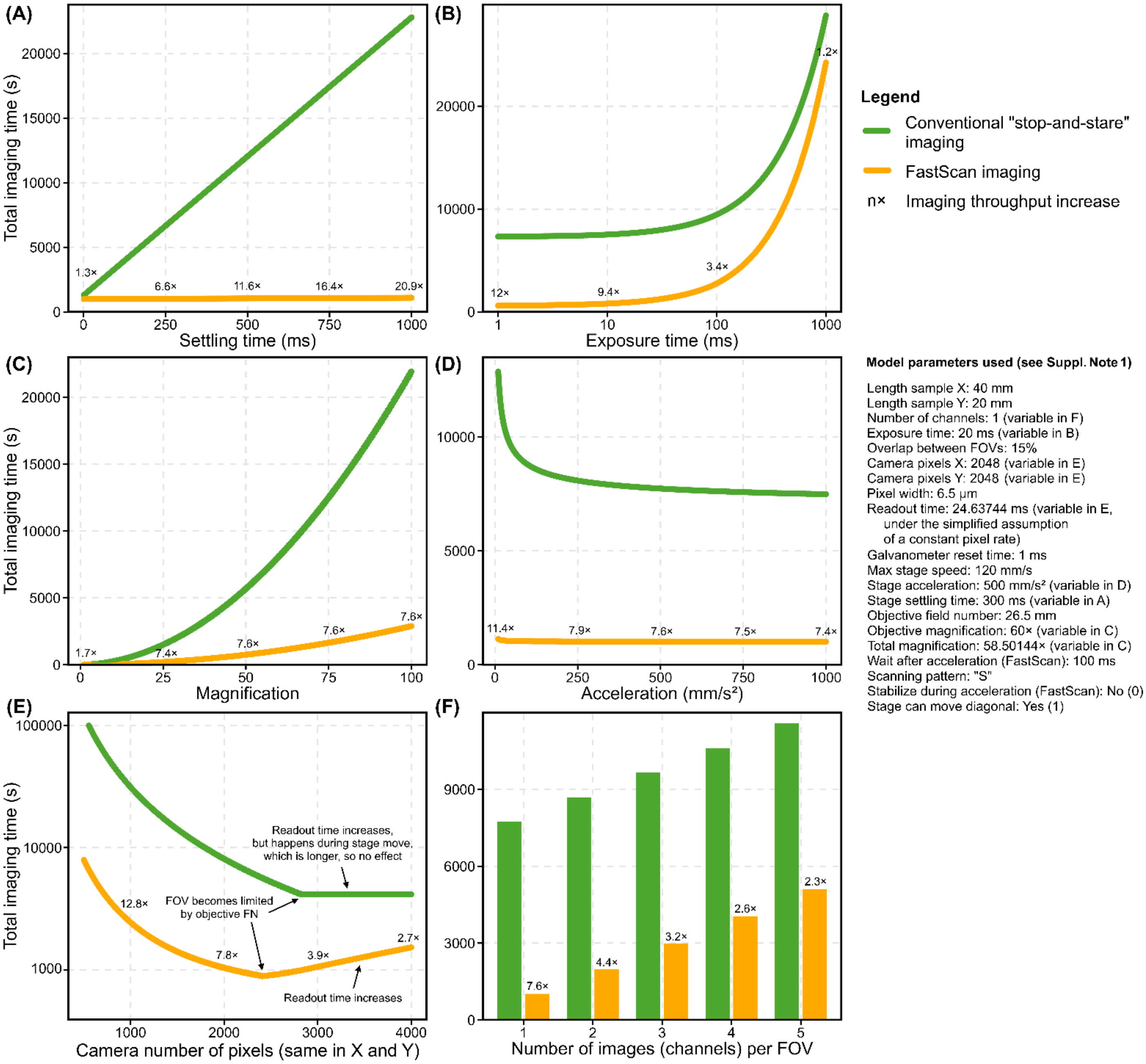


**Figure S14:** Influence of six key parameters on the required imaging time for a typical microscopy slide (40 × 20 mm) using conventional tile scanning and FastScan imaging. The distance between both curves can be regarded as the eliminated stage overhead. The used model is the complex one described in full detail in Supplementary Note 1. The parameters for the model were chosen so as to represent our own FastScan module discussed in the main manuscript. **(A)** Influence of settling time of the stage after a move. FastScan imaging time increases only very slightly with settling time, as the stage only needs to settle at the end of a row of images. **(B)** Influence of exposure time. Decreasing exposure times increase the imaging throughput gain, since the stage overhead that can be eliminated becomes proportionally more significant. **(C)** Influence of magnification. The throughput gain remains relatively constant with increasing magnification, but the overall imaging time increases. The imaging times for both methods increase with discrete steps, since the number of images required for imaging the sample also increases in discrete steps. Both curves start at a magnification value of 1, since a magnification of 0 is impossible. **(D)** Influence of acceleration. The throughput gain remains relatively constant with increasing acceleration, but the overall imaging time decreases. Both curves start at an acceleration value of 10, since lower values result in extreme imaging times and are seldom used in light microscopy. **(E)** Influence of the number of camera pixels, with the assumption of an equal number of pixels in X and Y (square sensor chip). The camera readout time was adjusted accordingly, with the (simplified) assumption of a constant pixel rate. Increasing the number of pixels enlarges the usable FOV size, thus reducing the imaging time in both methods, up until a point where the FOV becomes limited by the FOV size of the microscope, rather than the camera chip. This point is reached earlier in FastScan imaging than in conventional imaging, since FastScan takes up more of the microscope FOV due to the sample motion (see main Fig. 2C). Beyond this point, the readout time of the camera still increases, though this only affects imaging time in FastScan imaging, as in conventional imaging, the readout time can happen during sample motion, which is typically much longer. Note: Most cameras can be cropped to the desirable region of interest, but this was not modelled here since the influence of cropping on readout time depends on many factors such as camera type, interface type, orientation of the pixel lines, etc. **(F)** Influence of the number of images required per FOV. This can be multiple channels, multiple illumination patterns (structured illumination), or any other reason for requiring multiple images of the same FOV. The effect of increasing the number of images is analogous to increasing the exposure time (see panel B).

### Supplementary Note 1: Theoretical model of imaging times with FastScan versus conventional start-stop tile scanning

This model calculates the total imaging time required for tile scan imaging (one Z-plane) of a sample with the FastScan technology, compared to conventional start-stop tile scanning. It also calculates the optimal stage velocity for FastScan imaging, the number of images required in X and Y, and the usable field of view (FOV) (i.e., the FOV that is illuminated for the entire exposure time).

The model takes as input the dimensions of your sample, your desired exposure time, and several hardware parameters such as the magnification, FOV of the microscope (objective), camera chip size, maximal stage velocity, etc… There are also several options built in to the model. You can choose between an S- or Z-scanning pattern, whether or not the stage can move in X and Y simultaneously, and whether the acceleration and deceleration ramps are included for FastScan-stabilized imaging, or only the continuous velocity regime. The model is described step-by-step below.

#### 1.1 Optimal FOV

To calculate the total imaging time, the first step is to calculate the maximum square (or rectangular) FOV size for both conventional imaging and FastScan imaging. These are not necessarily the same, as discussed below.

##### FOV conventional imaging

First, the maximal FOV for conventional start-stop imaging is calculated. The diameter of the maximal circular FOV of the microscope is given by:

$$\text{FOV}_{\text{mic, circle}} = \text{FN}_{\text{obj}}/\text{M}_{\text{obj}} \tag{1}$$

where $\text{FN}_{\text{obj}}$ is the field number of the objective and $\text{M}_{\text{obj}}$ is the magnification of the objective. This assumes that there are no further field stops beyond the objective. The maximal square FOV within this circular FOV is then given by:

$$\text{FOV}_{\text{mic, square}} = \text{FOV}_{\text{mic, circle}}/\sqrt{2} \tag{2}$$

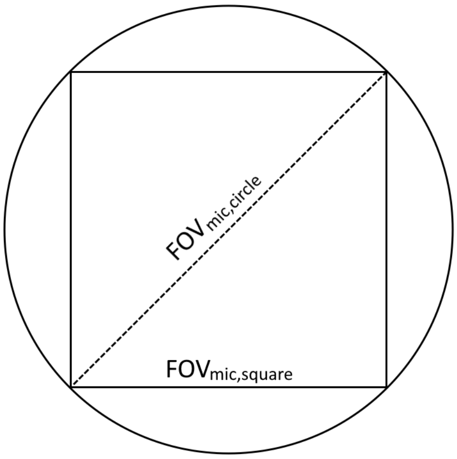


However, the effective FOV can be limited not only by the FOV of the microscope, but also by the chip size of the camera. The camera FOV at the sample can simply be calculated by dividing the chip size of the camera by the total magnification of the microscope $M_{\text{tot}}$ (which is often the same as $\text{M}_{\text{obj}}$, but not always).

$$\text{FOV}_{\text{cam, X}} = \frac{n_{\text{pixels, X}} \cdot w_{\text{pixel}}}{M_{\text{tot}}} \tag{3}$$

$$\text{FOV}_{\text{cam, Y}} = \frac{n_{\text{pixels, Y}} \cdot w_{\text{pixel}}}{M_{\text{tot}}} \tag{4}$$

where $w_{\text{pixel}}$ is the width of a pixel (assumed to be the same in X and Y), and $n_{\text{pixels, X}}$ and $n_{\text{pixels, Y}}$ are the number of pixels along X and Y, respectively.

To calculate the effective FOV for conventional imaging ($\text{FOV}_{\text{conv, X}}$ and $\text{FOV}_{\text{conv, Y}}$), both the microscope FOV and the camera FOV need to be taken into account. There are four possibilities (see the figure below):

1. $FOV_{cam, X} < FOV_{mic, square}$ and $FOV_{cam, Y} < FOV_{mic, square}$
2. $FOV_{cam, X} \geq FOV_{mic, square}$ and $FOV_{cam, Y} \geq FOV_{mic, square}$
3. $FOV_{cam, X} < FOV_{mic, square}$ and $FOV_{cam, Y} \geq FOV_{mic, square}$
4. $FOV_{cam, X} \geq FOV_{mic, square}$ and $FOV_{cam, Y} < FOV_{mic, square}$

In the first two cases, $FOV_{conv, X}$ is simply equal to the smallest of $FOV_{cam, X}$ and $FOV_{mic, square}$ and $FOV_{conv, Y}$ is equal to the smallest of $FOV_{cam, Y}$ and $FOV_{mic, square}$. In the third case, $FOV_{conv, X}$ is equal to $FOV_{cam, X}$ and $FOV_{conv, Y}$ is limited by either the circular FOV of the microscope (as in the figure) or by $FOV_{cam, Y}$. In the fourth case, $FOV_{conv, Y}$ is equal to $FOV_{cam, Y}$ and $FOV_{conv, X}$ is limited by either the circular FOV of the microscope (as in the figure) or by $FOV_{cam, X}$.

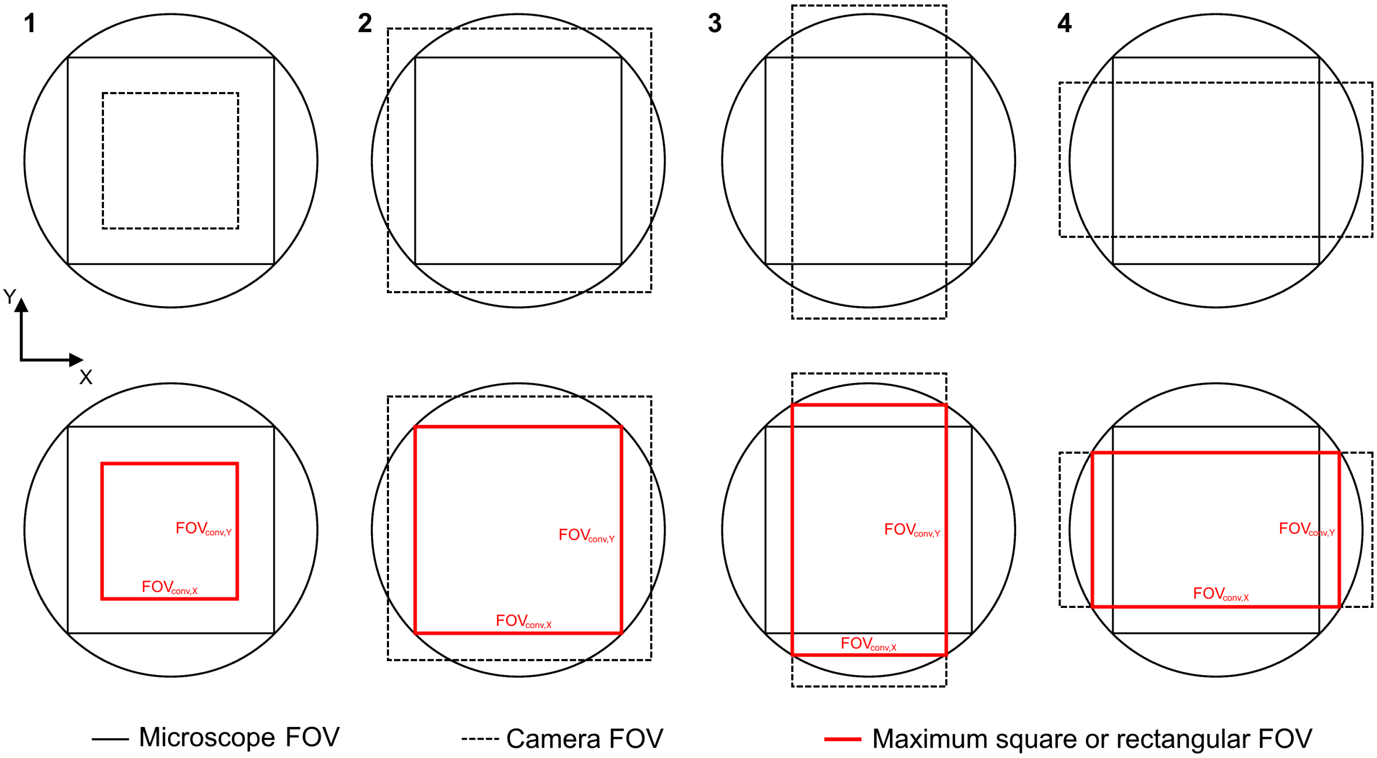


In cases 3 and 4, if the FOV along one axis is limited by the circular FOV of the microscope (i.e., the camera FOV extends beyond the circular FOV, as in the figure above), then the length of the effective FOV along that axis can be calculated using the Pythagorean theorem as:

case 3: $FOV_{conv, Y} = \sqrt{{FOV_{mic, circle}}^2 - {FOV_{cam, X}}^2}$

case 4: $FOV_{conv, X} = \sqrt{{FOV_{mic, circle}}^2 - {FOV_{cam, Y}}^2}$

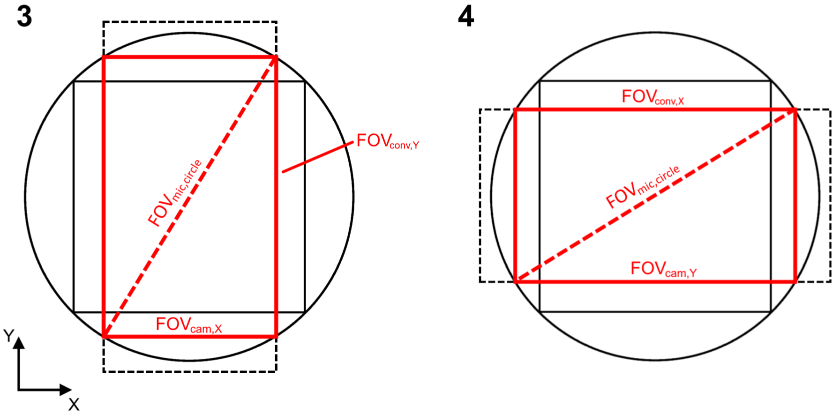


If the camera FOV does not extend beyond the circular FOV, then the length of the effective FOV in that axis is simply equal to the camera FOV in that axis. Summarized:

$$\text{FOV}_{\text{conv, X}} = \begin{cases} \text{FOV}_{\text{cam, X}} & \text{if } \text{FOV}_{\text{cam, X}} < \text{FOV}_{\text{mic, square}} \\ \text{FOV}_{\text{mic, square}} & \text{if } \text{FOV}_{\text{cam, X}} \geq \text{FOV}_{\text{mic, square}} \text{ and } \text{FOV}_{\text{cam, Y}} \geq \text{FOV}_{\text{mic, square}} \\ \min(\text{FOV}_{\text{cam, X}},\ \sqrt{{\text{FOV}_{\text{mic, circle}}}^2 - {\text{FOV}_{\text{cam, Y}}}^2}) & \text{if } \text{FOV}_{\text{cam, X}} \geq \text{FOV}_{\text{mic, square}} \text{ and } \text{FOV}_{\text{cam, Y}} < \text{FOV}_{\text{mic, square}} \end{cases} \tag{5}$$

$$\text{FOV}_{\text{conv, Y}} = \begin{cases} \text{FOV}_{\text{cam, Y}} & \text{if } \text{FOV}_{\text{cam, Y}} < \text{FOV}_{\text{mic, square}} \\ \text{FOV}_{\text{mic, square}} & \text{if } \text{FOV}_{\text{cam, Y}} \geq \text{FOV}_{\text{mic, square}} \text{ and } \text{FOV}_{\text{cam, X}} \geq \text{FOV}_{\text{mic, square}} \\ \min(\text{FOV}_{\text{cam, Y}},\ \sqrt{{\text{FOV}_{\text{mic, circle}}}^2 - {\text{FOV}_{\text{cam, X}}}^2}) & \text{if } \text{FOV}_{\text{cam, Y}} \geq \text{FOV}_{\text{mic, square}} \text{ and } \text{FOV}_{\text{cam, X}} < \text{FOV}_{mic,square} \end{cases} \tag{6}$$

##### FOV of FastScan imaging

Now that the maximum FOV size in X and Y are known for conventional imaging, the next step is to calculate the maximum FOV size for FastScan imaging. This may be different from the maximum FOV for conventional imaging, because the observed FOV is displaced a certain distance along the scanning axis (X-axis) during the exposure time. This means that, depending on their respective dimensions, some parts of the camera FOV may move out of the microscope FOV during the exposure time and other parts may enter the microscope FOV. The area that is visible throughout the entire exposure may thus be smaller for FastScan imaging than for conventional imaging.

A FastScan cycle includes a certain exposure time and a certain reset time. During the reset time, the camera is read out and the galvanometer mirror resets to its starting position. While the sample is moving continuously, both during the exposure and during the reset, only the motion that happens during the exposure time needs to fall within the bounds of the circular microscope FOV. This means that the proportion of the exposure time to the total duration of a FastScan cycle affects the maximum FOV size along the scanning axis. If, for instance, the exposure time is much shorter than the reset time (and thus the total cycle duration), then almost the entire square FOV of the microscope can be used, since the required displacement during the exposure time is very short (the total displacement of an FOV over a cycle is determined by the FOV width and the desired overlap).

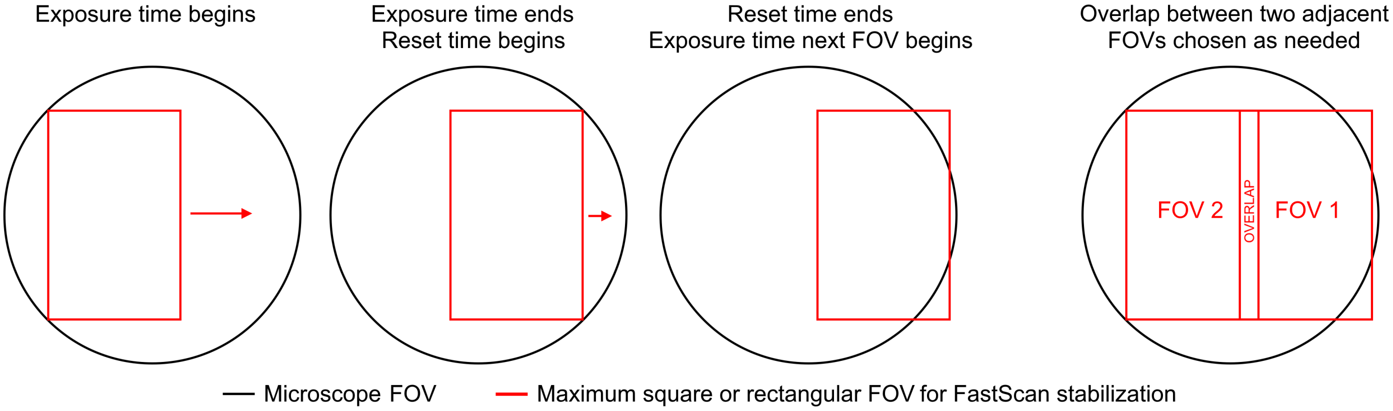


The first step in determining the maximum FOV is thus to determine the proportion of exposure time to cycle duration $p_{\text{exp}}$ as:

$$t_{\text{reset}} = \max(t_{\text{read}},\ t_{\text{galvo reset}}) \tag{7}$$

$$t_{\text{cycle}} = t_{\text{exp}} + t_{\text{reset}} \tag{8}$$

$$p_{\text{exp}} = \frac{t_{\text{exp}}}{t_{\text{cycle}}} \tag{9}$$

where $t_{\text{reset}}$ is the reset time required in each FastScan cycle, $t_{\text{read}}$ is the readout time of the camera, $t_{\text{galvo reset}}$ is the reset time of the galvo mirror, $t_{\text{cycle}}$ is the total time required for a cycle, and $t_{\text{exp}}$ is the exposure time.

**Side note**

If multiple images are required per FOV (e.g. color channels, illumination patterns, …), we can simplify the situation to an analogous situation with just one image per FOV. The time required to take multiple images of an FOV is equivalent to taking one image with an exposure time of:

$$t_{\text{exp}} = n_{\text{channels}} \cdot t_{\text{exp per channel}} + (n_{\text{channels}} - 1) \cdot t_{\text{read}} \tag{10}$$

where $n_{\text{channels}}$ is the number of images and $t_{\text{exp per channel}}$ is the exposure time per channel. This simplifies the model to just one exposure time and one readout time per FOV, irrespective of the number of channels per FOV. When $n_{\text{channels}}$ is 1, the exposure time is just the exposure time per channel. This simplification is applicable to conventional imaging and also to FastScan imaging, provided that the multiple channels are acquired within one scan, and not sequentially over multiple scans. This can be achieved by scanning at a slower velocity and resetting the galvo only after $n_{\text{channels}}$ images, instead of after every image.

Two important values are now calculated that are used here and further throughout the model. The first is the displacement of an FOV over a full FastScan cycle (exposure + reset), relative to the width of that FOV in the scanning axis. Since the cycles should ideally follow each other immediately without any waiting step, and since the next FOV must be at the appropriate starting position at the start of the next cycle, this value is simply:

$$\Delta x_{\text{rel}} = 1 - \text{OVL}_{\text{rel}} \tag{11}$$

where $\text{OVL}_{\text{rel}}$ is the overlap relative to the FOV width (e.g., for a 100 μm wide FOV, an $\text{OVL}_{\text{rel}}$ of 0.15 would mean 15 μm of overlap). The second value is the ratio of the width of the total field required during an exposure time (i.e. the width of the field that needs to fit into the microscope FOV in the scanning axis) relative to the width of the FOV in the scanning axis. This value is used as a multiplier to convert effective FastScanned FOV to the required FOV at the microscope (objective). It is calculated as:

$$r_{\text{FOV}} = 1 + \Delta x_{\text{rel}} \cdot p_{\text{exp}} \tag{12}$$

These concepts are illustrated below, for an FOV width normalized to 1.

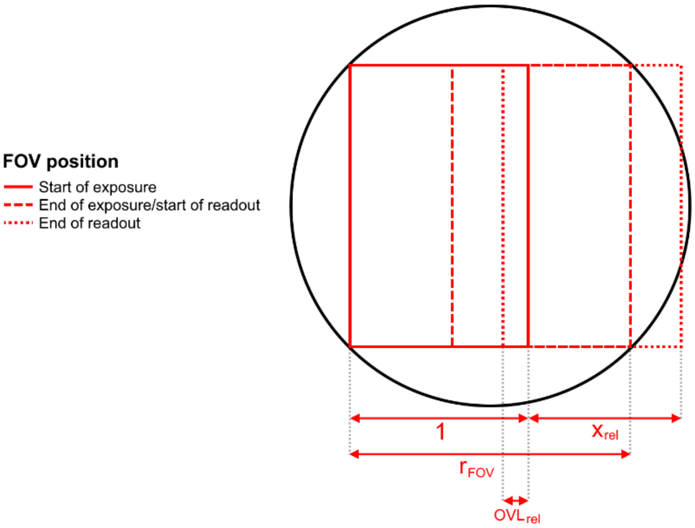



**Example**

If a FastScan FOV is 200 μm wide, and the desired overlap is 20%, the FOV will move by 160 μm ($\Delta x_{\text{rel}} = 0.8$) over an entire cycle. Suppose the exposure time is 50 ms and the reset time is also 50 ms ($p_{\text{exp}} = 0.5$). Half of this move ($\Delta x_{\text{rel}} \times p_{\text{exp}} = 0.4$) will then be during the exposure time, and half (0.4) during the reset time. To convert the FastScan FOV to the field required in the microscope objective (or vice versa), a factor of 1+0.4 = 1.4 ($r_{\text{FOV}}$) should thus be used.

The maximum FOV for FastScan imaging can now be determined in the exact same way as the FOV for conventional imaging (see above), with four different cases, except that the factor $r_{\text{FOV}}$ has to be used for the scanning axis when switching from effective FastScan FOV to area used of the microscope FOV or vice versa. The four possibilities are now (see the figure below):

1. $\text{FOV}_{\text{cam, X}} \cdot r_{\text{FOV}} < \text{FOV}_{\text{mic, square}}$ and $\text{FOV}_{\text{cam, Y}} < \text{FOV}_{\text{mic, square}}$
2. $\text{FOV}_{\text{cam, X}} \cdot r_{\text{FOV}} \geq \text{FOV}_{\text{mic, square}}$ and $\text{FOV}_{\text{cam, Y}} \geq \text{FOV}_{\text{mic, square}}$
3. $\text{FOV}_{\text{cam, X}} \cdot r_{\text{FOV}} < \text{FOV}_{\text{mic, square}}$ and $\text{FOV}_{\text{cam, Y}} \geq \text{FOV}_{\text{mic, square}}$
4. $\text{FOV}_{\text{cam, X}} \cdot r_{\text{FOV}} \geq \text{FOV}_{\text{mic, square}}$ and $\text{FOV}_{\text{cam, Y}} < \text{FOV}_{\text{mic, square}}$

In the first two cases, $\text{FOV}_{\text{FS, X}}$ is equal to the smallest of $\text{FOV}_{\text{cam, X}}$ and $\text{FOV}_{\text{mic, square}}/r_{\text{FOV}}$ and $\text{FOV}_{\text{FS, Y}}$ is equal to the smallest of $\text{FOV}_{\text{cam, Y}}$ and $\text{FOV}_{\text{mic, square}}$. In the third case, $\text{FOV}_{\text{FS, X}}$ is equal to $\text{FOV}_{\text{cam, X}}$ and $\text{FOV}_{\text{FS, Y}}$ is limited by either the circular FOV of the microscope (as in the figure) or by $\text{FOV}_{\text{cam, Y}}$. In the fourth case, $\text{FOV}_{\text{FS, Y}}$ is equal to $\text{FOV}_{\text{cam, Y}}$ and $\text{FOV}_{\text{FS, X}}$ is limited by either the circular FOV of the microscope (as in the figure) or by $\text{FOV}_{\text{cam, X}}$.

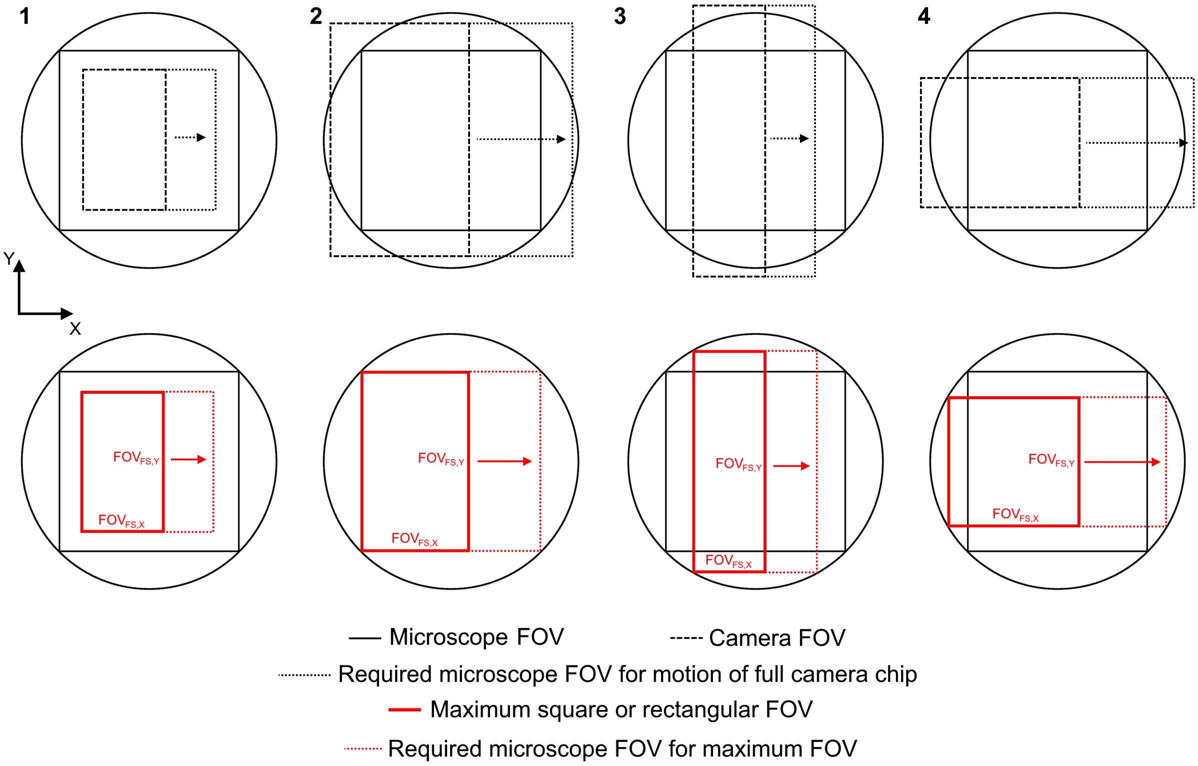


**Side note**

At present, the size of camera sensors is increasing more quickly than that of the microscope FOV, which is limited by the laws of optics. We can therefore expect the appearance of cameras that can image the entirety of the microscope FOV at once. Such cameras would provide considerable flexibility in the choice of camera FOV to use for the imaging. For conventional tile-scanning imaging, the optimal FOV is simply the largest square that fits within the microscope FOV. This situation is less clear-cut, however, for FastScan imaging.

Intuitively, one might think that in case 2, if the camera chip is large enough anyway, the rectangular $\text{FOV}_{\text{FS}}$ as shown above might not be optimal for imaging throughput, and that aiming for a more square-shaped $\text{FOV}_{\text{FS}}$ by cropping the sensor slightly more in Y and slightly less in X, as in case 4, could result in a higher throughput. We prove here that this is in fact not the case, and that the imaging throughput is optimal when the camera is cropped such that its rectangular $\text{FOV}_{\text{FS, X}}$ covers the inscribed square of the microscope FOV when the motion of the FOV is included (in mathematical terms: $\text{FOV}_{\text{FS, X}} \cdot r_{\text{FOV}} = \text{FOV}_{\text{mic, square}}$). Note that later on in this model, the FOV will be further optimized for the actual sample size input, at which point the FOV may slightly deviate from this rule.

Let us analyze this in more detail. Given the circular microscope $\text{FOV}_{\text{mic,circle}}$ and a total area used by the camera FOV during its motion, e.g., $\text{FOV}_{\text{FS, X}} \cdot r_{\text{FOV}}$ (where $0 < \text{FOV}_{\text{FS, X}} \cdot r_{\text{FOV}} < \text{FOV}_{\text{mic,circle}}$), the maximum corresponding camera FOV height $\text{FOV}_{\text{FS, Y}}$ that fits within the microscope FOV is:

$$\text{FOV}_{\text{FS, Y}} = 2\sqrt{(\text{FOV}_{\text{mic, circle}}/2)^2 - (\text{FOV}_{\text{FS, X}} \cdot r_{\text{FOV}}/2)^2} \tag{13}$$

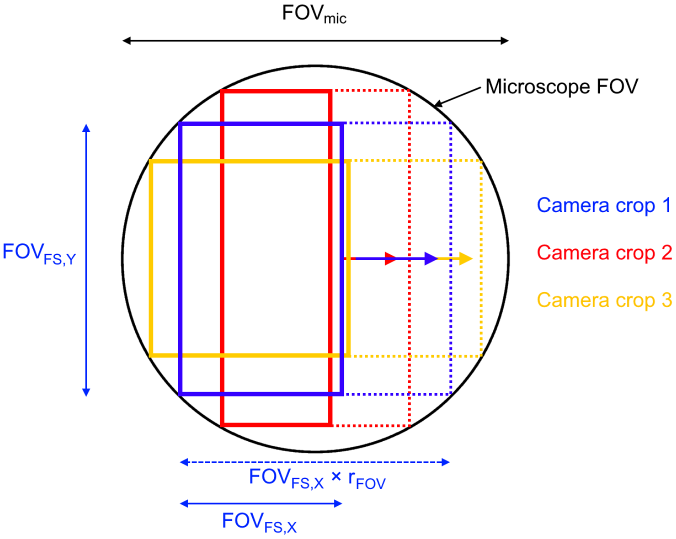


The figure above shows different possible crop sizes for a hypothetical camera that can capture the full microscope FOV. Any rectangular region that fits inside the full microscope FOV can in principle be used to create a stitched image.

Ignoring later optimizations for actual sample size for now, the optimal scanning speed v is given by the distance travelled during one exposure and one readout time as:

$$v = \frac{\text{FOV}_{\text{FS, X}} \cdot \Delta x_{\text{rel}}}{t_{\text{exp}} + t_{\text{read}}} \tag{14}$$

the rate at which the sample area is imaged $s$ is then:

$$s = \text{FOV}_{\text{FS, Y}} \cdot v \tag{15}$$

$$= 2\sqrt{(\text{FOV}_{\text{mic,circle}}/2)^2 - (\text{FOV}_{\text{FS, X}} \cdot r_{\text{FOV}}/2)^2} \frac{\text{FOV}_{\text{FS, X}} \cdot \Delta x_{\text{rel}}}{t_{\text{exp}} + t_{\text{read}}} \tag{16}$$

$$= \frac{\text{FOV}_{\text{FS, X}} \cdot \Delta x_{\text{rel}} \sqrt{(\text{FOV}_{\text{mic,circle}})^2 - (\text{FOV}_{\text{FS, X}} \cdot r_{\text{FOV}})^2}}{t_{\text{exp}} + t_{\text{read}}} \tag{17}$$

For a given $\text{FOV}_{\text{mic,circle}}$, $t_{\text{exp}}$, $t_{\text{read}}$, and overlap ($\Delta x_{\text{rel}}$) the equation above always has an optimum when $\text{FOV}_{\text{FS, X}} \cdot r_{\text{FOV}} = \text{FOV}_{\text{FS, Y}} = \text{FOV}_{\text{mic,circle}}/\sqrt{2}$, which corresponds to the largest square that can be inscribed in the microscope FOV. Given a camera that can image the full circular microscope FOV, the fastest possible tile scanning is thus achieved when using FastScan and cropping the camera sensor such that its FOV along the non-scanning axis is $\text{FOV}_{\text{mic,circle}}/\sqrt{2}$ and its FOV along the scanning axis is $\text{FOV}_{\text{mic,circle}}/(r_{\text{FOV}} \cdot \sqrt{2})$.

In cases 3 and 4, if the FOV along one axis is limited by the circular FOV of the microscope (i.e., the camera FOV $\boldsymbol{\cdot}\, r_{\textbf{FOV}}$ extends beyond the circular FOV, as in the figure above), then the length of the effective FOV along that axis can be calculated using the Pythagorean theorem as:

$$\text{case 3: } FOV_{FS,\ Y} = \sqrt{{\text{FOV}_{\text{mic, circle}}}^2 - (\text{FOV}_{cam,X} \cdot r_{\text{FOV}})^2}$$

$$\text{case 4: } FOV_{FS,\ X} = \frac{\sqrt{{\text{FOV}_{\text{mic, circle}}}^2 - {\text{FOV}_{\text{cam, Y}}}^2}}{\mathbf{r_{FOV}}}$$

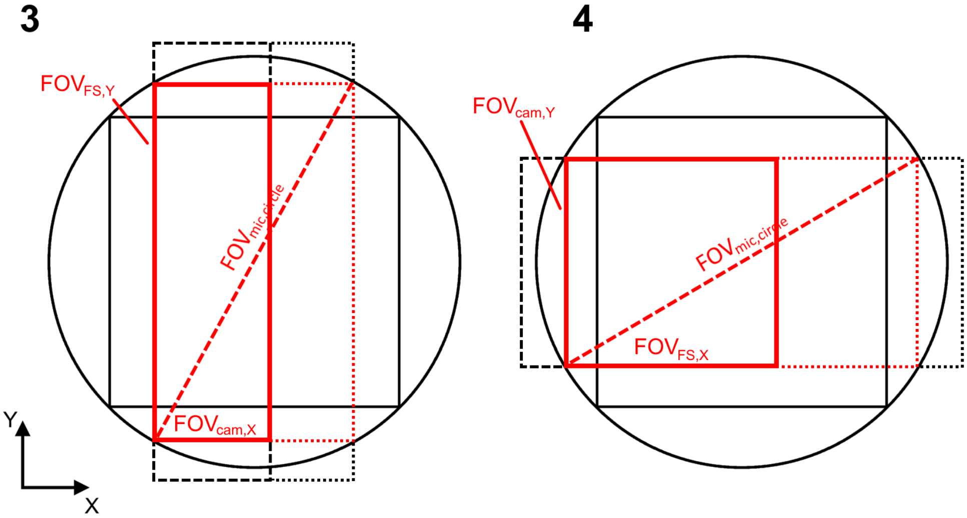


If the camera FOV does not extend beyond the circular FOV, then the length of the effective FOV in that axis is simply equal to the camera FOV in that axis. Summarized:

$$
\text{FOV}_{\text{FS, X}} = \begin{cases} \text{FOV}_{\text{cam, X}} & \text{if } \text{FOV}_{\text{cam, X}} \cdot r_{\text{FOV}} < \text{FOV}_{\text{mic, square}} \\ \text{FOV}_{\text{mic, square}} / r_{\text{FOV}} & \text{if } \text{FOV}_{\text{cam, X}} \cdot r_{\text{FOV}} \geq \text{FOV}_{\text{mic, square}} \text{ and } \text{FOV}_{\text{cam, Y}} \geq \text{FOV}_{\text{mic, square}} \\ \min(\text{FOV}_{\text{cam, X}}, \frac{\sqrt{{\text{FOV}_{\text{mic, circle}}}^2 - {\text{FOV}_{\text{cam, Y}}}^2}}{r_{\text{FOV}}}) & \text{if } \text{FOV}_{\text{cam, X}} \cdot r_{\text{FOV}} \geq \text{FOV}_{\text{mic, square}} \text{ and } \text{FOV}_{\text{cam, Y}} < \text{FOV}_{\text{mic, square}} \end{cases} \tag{18}
$$

$$
\text{FOV}_{\text{FS, Y}} = \begin{cases} \text{FOV}_{\text{cam, Y}} & \text{if } \text{FOV}_{\text{cam, Y}} < \text{FOV}_{\text{mic, square}} \\ \text{FOV}_{\text{mic, square}} & \text{if } \text{FOV}_{\text{cam, Y}} \geq \text{FOV}_{\text{mic, square}} \text{ and } \text{FOV}_{\text{cam, X}} \cdot r_{\text{FOV}} \geq \text{FOV}_{\text{mic, square}} \\ \min(\text{FOV}_{\text{cam, Y}}, \sqrt{{\text{FOV}_{\text{mic, circle}}}^2 - (\text{FOV}_{\text{cam, X}} \cdot r_{\text{FOV}})^2}) & \text{if } \text{FOV}_{\text{cam, Y}} \geq \text{FOV}_{\text{mic, square}} \text{ and } \text{FOV}_{\text{cam, X}} \cdot r_{\text{FOV}} < \text{FOV}_{\text{mic, square}} \end{cases} \tag{19}
$$

#### 1.2 Number of images

Now that the FOV size is known for both conventional and FastScan imaging, we can calculate the number of images required to tile scan the sample.

##### Real distance between adjacent FOVs

First, the real distances $\Delta$x between adjacent FOVs is calculated. These are the distances that the stage will move between each FOV. They are calculated by multiplying the relative distance between FOVs with the size of the FOVs.

$$
\Delta x_{\text{conv}} = \Delta x_{\text{rel}} \cdot \text{FOV}_{\text{conv, X}} \tag{20}
$$

$$
\Delta y_{\text{conv}} = \Delta x_{\text{rel}} \cdot \text{FOV}_{\text{conv, Y}} \tag{21}
$$

$$
\Delta x_{\text{FS}} = \Delta x_{\text{rel}} \cdot \text{FOV}_{\text{FS, X}} \tag{22}
$$

$$
\Delta y_{\text{FS}} = \Delta x_{\text{rel}} \cdot \text{FOV}_{\text{FS, Y}} \tag{23}
$$

##### Number of images required to image the sample

To image the entire sample, multiple FOVs need to be imaged. The number of images n required along an axis is roughly equal to the length of the sample divided by the real distance between each FOV. However, one overlap length should first be subtracted from the sample length in that axis, since the $n^{\text{th}}$ FOV only becomes necessary once the sample is longer than (n-1 distances between FOVs) + (1 overlap distance), as illustrated in the figure below. The number of images should be a whole number so the calculated value is rounded up. The minimum number of images required should be one (e.g., so that no negative values are obtained when the sample is smaller than 1 overlap region).

$$
n_{\text{conv, X}} = \max\left(1, \left\lceil \frac{l_{\text{sample, X}} - \text{OVL}_{\text{rel}} \cdot \text{FOV}_{\text{conv, X}}}{\Delta x_{\text{conv}}} \right\rceil\right) \tag{24}
$$

$$n_{\text{conv, Y}} = \max\left(1, \left\lceil \frac{l_{\text{sample, Y}} - \text{OVL}_{\text{rel}} \cdot \text{FOV}_{\text{conv, Y}}}{\Delta y_{\text{conv}}} \right\rceil\right) \tag{25}$$

$$n_{\text{FS, X}} = \max\left(1, \left\lceil \frac{l_{\text{sample, X}} - \text{OVL}_{\text{rel}} \cdot FOV_{\text{FS, X}}}{\Delta x_{\text{FS}}} \right\rceil\right) \tag{26}$$

$$n_{\text{FS, Y}} = \max\left(1, \left\lceil \frac{l_{\text{sample, Y}} - \text{OVL}_{\text{rel}} \cdot FOV_{FS,Y}}{\Delta y_{\text{FS}}} \right\rceil\right) \tag{27}$$

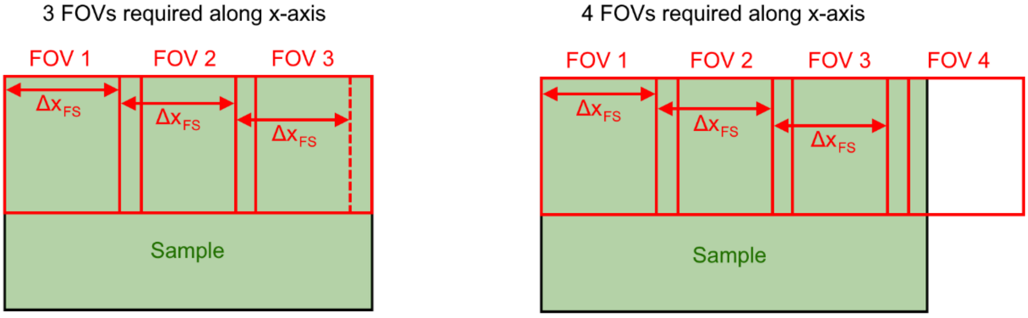


#### 1.3 FastScan velocity

In most cases, the required sample velocity for FastScan tile scanning as fast as possible, can simply be calculated as the real displacement in the scanning axis of one FOV divided by the FastScan cycle time:

$$v_{\text{FS, std}} = \frac{\Delta x_{\text{FS}}}{t_{\text{cycle}}} \tag{28}$$

However, in some cases the sample velocity will be limited by other factors. The first factor is the maximum possible (or user-defined) velocity of the specific sample stage of the microscope. If the maximum stage velocity is lower than the calculated velocity above, a special case occurs, as described below.

**If $v_{\textbf{max}} < v_{\textbf{FS, std}}$**

then FastScan imaging at $v_{\text{FS, std}}$ is not possible, and the $v_{\text{max}}$ becomes the effective sample velocity.

Since the stage velocity is then lower, and the displacement between FOVs remains the same, the FastScan cycle time should effectively become longer. The cycle time will then be:

$$t_{\text{cycle}} = \frac{\Delta x_{\text{FS}}}{v_{\text{max}}} \tag{29}$$

where $v_{\text{max}}$ is the maximum stage velocity. However, since $t_{\text{cycle}}$ affects $p_{\text{exp}}$, which in turn affects $r_{\text{FOV}}$, which in turn affects the optimal FOV size, which in turn affects $\Delta x_{\text{FS}}$ again, this creates a circular reasoning.

Due to the conditional nature of the FOV calculations, the solution needs to be found iteratively. In order to find the actual maximum FOV size and cycle time in this situation, the model runs an iterative loop of calculating $t_{\text{cycle}}$, recalculating the FOV, recalculating $\Delta x_{\text{FS}}$, recalculating the cycle time, etc… a total of 100 times, or until the loop has converged to a solution (i.e., the loop returns the same FOV size five times in a row), which was found to be more than sufficient to obtain values with precisions of more than ten decimals. The actual calculations for the FOV size and $\Delta x_{\text{FS}}$ within the loop are the exact same as those described above. After the loop has run, the number of images required for FastScan imaging are recalculated with the new FOV size.

The second factor that may influence the stage velocity, is whether FastScan stabilization is only active during the continuous velocity regime, or also during acceleration and deceleration of the sample. In the latter case, acceleration starts while the first FOV is already in view and deceleration ends right at the end of the sample. In the first case however, a “run-up” distance is required before and after the region to be imaged so that the sample can accelerate while it is not yet into view and decelerate after the sample has left the view. We have found that the first approach may produce better image quality in some situations, since acceleration and deceleration can cause large vibrations in the stage which cannot be compensated by the galvo.

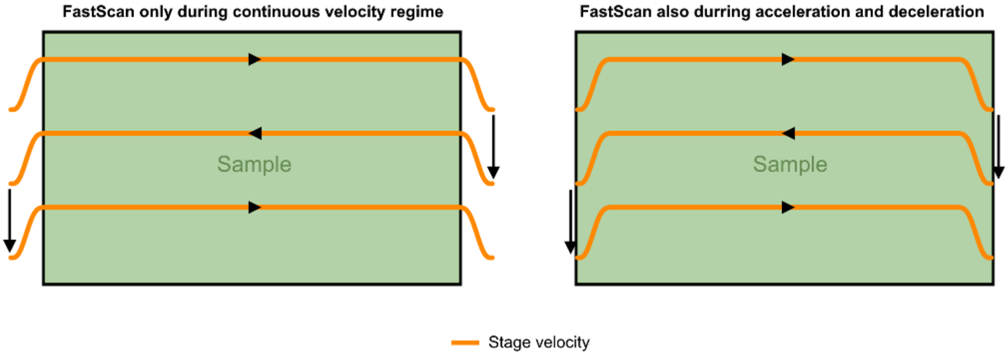


**If FastScan is only active during the continuous velocity regime (and not during acceleration and deceleration)**

In this case, there is a trade-off to be considered. The higher the stage velocity during FastScan stabilization, the faster a row of the sample can be imaged, but also the longer it takes for the stage to accelerate and decelerate before and after each row of the sample respectively. At high stage velocities, the time won by faster scanning of the sample can actually be lower than the time lost for acceleration and deceleration. There thus exists an optimal velocity $v_{\text{opt}}$ that may be lower than $v_{\text{FS, std}}$ and $v_{\text{max}}$.

We also define an optional time $t_{\text{wait}}$ between the end of acceleration and the start of imaging, which may further improve the image quality of the first few images in each row, since residual vibrations may persist for a while after acceleration. When including an optional $t_{\text{wait}}$, it depends on the scanning pattern if $t_{\text{wait}}$ needs to be added once or twice. When scanning in a Z-pattern, $t_{\text{wait}}$ is only required once after acceleration, and is not needed before deceleration. When scanning in an S-pattern however, $t_{\text{wait}}$ is added before deceleration as well, since it will be required before acceleration in the other direction of the next row in any case, so that extra distance needs to be travelled by the stage in the previous row too.

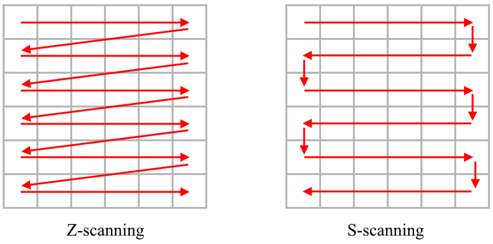


For optimal imaging throughput in this situation, the stage velocity should be chosen so that the sum of the time spent during acceleration, deceleration, continuous stage velocity regime, and the optional waiting time is minimal. To find the minimum:

$$\frac{dt}{dv}\left(t_{\text{FS}}(v) + 2 \cdot t_{\text{ramp}}(v) + k \cdot t_{wait}\right) = 0 \tag{30}$$

where $t_{\text{FS}}$ is the time required for imaging one row of the sample at a constant velocity, $t_{\text{ramp}}$ the time required for acceleration from zero to that velocity, $t_{\text{wait}}$ the optional wait time, and k = 1 for Z-scanning and k = 2 for S-scanning. The stage acceleration is assumed as a constant value in this model, and acceleration and deceleration times are assumed equal.

$$\frac{dt}{dv} t_{\text{FS}}(v) + \frac{dt}{dv}(2 \cdot t_{\text{ramp}}(v)) + \frac{dt}{dv} k \cdot t_{\text{wait}} = 0 \tag{31}$$

$$\frac{dt}{dv} t_{\text{FS}}(v) + 2 \cdot \frac{dt}{dv} t_{\text{ramp}}(v) = 0 \tag{32}$$

The time $t_{\text{FS}}$ is equal to the length of one row of FOVs ($l_{\text{row}}$) divided by the velocity.

$$t_{\text{FS}}(v) = \frac{l_{\text{row}}}{v} \tag{33}$$

And the length of one row is equal to the number of images ($n_{\text{FS, X}}$) required to fully image that row, multiplied by the distance between adjacent FOVs.

$$t_{\text{FS}}(v) = \frac{n_{\text{FS, X}} \cdot \Delta x_{\text{FS}}}{v} \tag{34}$$

The time $t_{\text{ramp}}$ is equal to the velocity divided by the stage acceleration $a$.

$$t_{\text{ramp}}(v) = \frac{v}{a} \tag{35}$$

Filling in $t_{\text{FS}}$ and $t_{\text{ramp}}$ in the derivative gives:

$$\frac{dt}{dv} \frac{n_{\text{FS, X}} \cdot \Delta x_{\text{FS}}}{v} + 2 \cdot \frac{dt}{dv} \frac{v}{a} = 0 \tag{36}$$

Solving for v gives:

$$n_{\text{FS, X}} \cdot \Delta x_{\text{FS}} \cdot \frac{dt}{dv} \frac{1}{v} + \frac{2}{a} \cdot \frac{dt}{dv} v = 0 \tag{37}$$

$$n_{\text{FS, X}} \cdot \Delta x_{\text{FS}} \cdot \frac{-1}{v^2} + \frac{2}{a} \cdot 1 = 0 \tag{38}$$

$$\frac{-a \cdot n_{\text{FS, X}} \cdot \Delta x_{\text{FS}} + 2 \cdot v^2}{a \cdot v^2} = 0 \tag{39}$$

$$2 \cdot v^2 - a \cdot n_{\text{FS, X}} \cdot \Delta x_{\text{FS}} = 0 \tag{40}$$

$$v_{\text{opt}} = \sqrt{\frac{a \cdot n_{\text{FS, X}} \cdot \Delta x_{\text{FS}}}{2}} \tag{41}$$

If this optimized velocity $v_{\text{opt}}$ is lower than both $v_{\text{max}}$ and $v_{\text{FS, std}}$, then $v_{\text{opt}}$ is the velocity used for FastScan imaging. Similar to the situation described above (where $v_{\text{max}}$ is lower than $v_{\text{FS, std}}$), lowering the velocity means that the cycle time increases, the available FOV size increases, and thus the distance between FOVs increases. A similar iterative loop is thus run as before (see above). The number of images required for scanning one row also changes with the FOV size, and is thus also included in the loop. After the loop has run, the number of images required for FastScan imaging are recalculated with the new FOV size. The effective velocity for FastScan imaging ($v_{\text{eff}}$) is then set as the lowest of $v_{\text{opt}}$, $v_{\text{max}}$, and $v_{\text{FS, std}}$.

#### 1.4 FOV correction

Now, the number of images required along each axis and the scanning velocity are known. However, an additional correction is required in the FOV size. As discussed earlier, with decreasing exposure time, $p_{\text{exp}}$ decreases, and thus the FOV size can be increased to be able to image the sample with fewer images. However, this increase in FOV size is only beneficial if it results in the number of images decreasing. If the FOV size increases by a small amount, but the amount of images required for the sample stays the same, then actually the imaging time will increase, because the distance that needs to be travelled becomes slightly longer. Within a range of the same number of images required, the imaging time thus actually increases with decreasing exposure times. To prevent this from happening, the FOV size should simply be set at the smallest FOV possible that is still large enough to image the sample with n images (calculated above).

$$\Delta x_{\text{conv}} = \frac{l_{\text{sample, X}} - \text{OVL}_{\text{rel}} \cdot \text{FOV}_{\text{conv, X}}}{n_{\text{conv, X}}} \tag{42}$$

$$\Delta x_{\text{conv}} = \frac{l_{\text{sample, X}} - \text{OVL}_{\text{rel}} \cdot \frac{\Delta x_{\text{conv}}}{\Delta x_{\text{rel}}}}{n_{\text{conv, X}}} \tag{43}$$

$$\Delta x_{\text{conv}} = \frac{l_{\text{sample, X}}}{n_{\text{conv, X}} + \frac{\text{OVL}_{\text{rel}}}{\Delta x_{\text{rel}}}} \tag{44}$$

$$\text{FOV}_{\text{conv, X}} = \frac{\Delta x_{\text{conv}}}{\Delta x_{\text{rel}}} \tag{45}$$

$$\Delta y_{\text{conv}} = \frac{l_{\text{sample, Y}}}{n_{\text{conv, Y}} + \frac{\text{OVL}_{\text{rel}}}{\Delta x_{\text{rel}}}} \tag{46}$$

$$\text{FOV}_{\text{conv, Y}} = \frac{\Delta y_{\text{conv}}}{\Delta x_{\text{rel}}} \tag{47}$$

$$\Delta x_{\text{FS}} = \frac{l_{\text{sample, X}}}{n_{\text{FS, X}} + \frac{\text{OVL}_{\text{rel}}}{\Delta x_{\text{rel}}}} \tag{48}$$

$$FOV_{\text{FS, X}} = \frac{\Delta x_{\text{FS}}}{\Delta x_{\text{rel}}} \tag{49}$$

$$\Delta y_{\text{FS}} = \frac{l_{\text{sample, Y}}}{n_{\text{FS, Y}} + \frac{\text{OVL}_{\text{rel}}}{\Delta x_{\text{rel}}}} \tag{50}$$

$$FOV_{FS,Y} = \frac{\Delta y_{\text{FS}}}{\Delta x_{\text{rel}}} \tag{51}$$

The effective velocity for FastScan imaging is then also recalculated accordingly with these new FOV dimensions, in the same manner as described above. If FastScan is active during acceleration and deceleration, then the effective velocity becomes:

$$v_{\text{eff}} = \min(v_{\text{max}}, \frac{\Delta x_{\text{FS}}}{t_{\text{exp}} + t_{\text{reset}}}) \tag{52}$$

Otherwise:

$$v_{\text{eff}} = \min(v_{\text{max}}, \frac{\Delta x_{\text{FS}}}{t_{\text{exp}} + t_{\text{reset}}}, \sqrt{\frac{a \cdot n_{\text{FS, X}} \cdot \Delta x_{\text{FS}}}{2}}) \tag{53}$$

#### 1.5 Moving time

In order to calculate the total imaging time, the duration of the different components of the imaging session need to be summed. In conventional imaging, the imaging consists of the exposure times, displacements between adjacent FOVs in X, displacements between rows in Y, and settling times. The time for a single displacement between two FOVs in X can be calculated as follows.

##### Time to next FOV in conventional imaging

The maximum velocity for an X-displacement is only limited by the maximum (hardware-limited or user-defined) velocity of the stage. There are two possibilities (see figure): 1. The stage starts accelerating for the move, but never reaches its maximum velocity as the move is too short. In this scenario, the first half of the move is acceleration, and the second half is deceleration so that the velocity at the end of the move is zero. 2. The stage starts accelerating, and then reaches its maximum velocity before reaching the midpoint of the move. The stage then moves at a constant velocity up until the midpoint and for an equal distance beyond that, and then starts decelerating, so that the velocity at the end of the move is zero.

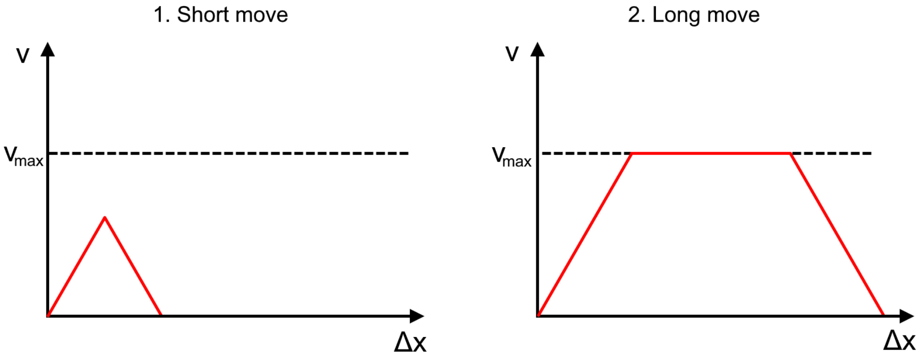


Determining which of these two possibilities happens can be done by determining if the time to reach maximum stage velocity is shorter than the time to reach the midpoint of the displacement (scenario 2) or longer (scenario 1).

$$t_{\text{toVmax}} = \frac{v_{\text{max}}}{a} \tag{54}$$

$$t_{\text{half}\Delta\text{x, conv}} = \sqrt{\frac{2 \cdot \frac{\Delta x_{\text{conv}}}{2}}{a}} \tag{55}$$

The lowest of these two is set as the ramp time $t_{\text{ramp, X, conv}}$ (= duration of acceleration = duration of deceleration).

$$t_{\text{ramp, X, conv}} = \min(t_{\text{toVmax}}, t_{\text{half}\Delta\text{x, conv}}) \tag{56}$$

The distance that is traveled during this ramp time is given by:

$$\Delta x_{\text{ramp, conv}} = \frac{a \cdot {t_{\text{ramp, X, conv}}}^2}{2} \tag{57}$$

The distance that is left for the stage to travel at its maximum velocity is then:

$$\Delta x_{\text{atVmax, conv}} = \Delta x_{\text{conv}} - 2 \cdot \Delta x_{\text{ramp, conv}} \tag{58}$$

Then, the time required for this distance at maximum velocity is calculated as:

$$t_{\text{atVmax, X, conv}} = \frac{\Delta x_{\text{atVmax, conv}}}{v_{\text{max}}} \tag{59}$$

The total time required for the displacement in X is then:

$$t_{\Delta\text{x, conv}} = t_{\text{atVmax, X, conv}} + 2 \cdot t_{\text{ramp, X, conv}} \tag{60}$$

##### Time to next row in conventional imaging

The move time between two rows is then calculated. If the sample is being scanned in an S-pattern, then the time required to move to the next row ($t_{\Delta\text{row, conv}}$) is equal to the time required for a Y-displacement in conventional imaging ($t_{\Delta\text{y, conv}}$) and can be calculated in the exact same manner as the time required for an X-displacement (see above), using $\Delta y_{\text{conv}}$ instead of $\Delta x_{\text{conv}}$.

$$t_{\text{half}\Delta\text{y, conv}} = \sqrt{\frac{2 \cdot \frac{\Delta y_{\text{conv}}}{2}}{a}} \tag{61}$$

$$t_{\text{ramp , Y, conv}} = \min(t_{\text{toVmax}},\ t_{\text{half}\Delta\text{y, conv}}) \tag{62}$$

$$\Delta y_{\text{ramp, conv}} = \frac{a \cdot {t_{\text{ramp, Y, conv}}}^2}{2} \tag{63}$$

$$\Delta y_{\text{atVmax, conv}} = \Delta y_{\text{conv}} - 2 \cdot \Delta y_{\text{ramp, conv}} \tag{64}$$

$$t_{\text{atVmax, Y, conv}} = \frac{\Delta y_{\text{atVmax, conv}}}{v_{\text{max}}} \tag{65}$$

$$t_{\Delta\text{y, conv}} = t_{\text{atVmax, Y, conv}} + 2 \cdot t_{\text{ramp, Y, conv}} \tag{66}$$

However, if the sample is being scanned in a Z-pattern, then the stage needs to return to the other end of the sample after each row. In this case, the time required to move to the next row is typically much longer. The move can then be split in two components: the displacement in Y between the rows, as calculated above, and the return displacement in X to the start of the next row. The time required for this return in X can also be calculated with the same method, but using the return distance instead of the displacement between two FOVs. For conventional imaging, the return distance is:

$$\Delta x_{\text{return, conv}} = (n_{\text{img, conv, X}} - 1) \cdot \Delta x_{\text{conv}} \tag{67}$$

The calculation for the time required for the return $t_{\text{return, conv}}$ then follows the same steps as above, with $\Delta x_{\text{return, conv}}$ instead of $\Delta x_{\text{conv}}$ or $\Delta y_{\text{conv}}$ (not shown). The actual time to move to the next row ($t_{\Delta\text{row, conv}}$) now depends on both $t_{\Delta\text{y, conv}}$ and $t_{\text{return, conv}}$. If the stage can move diagonally (X and Y simultaneously), then $t_{\Delta\text{row, conv}}$ is equal to the maximum of $t_{\Delta\text{y, conv}}$ and $t_{\text{return, conv}}$. If the stage can only move along one axis at a time, then $t_{\Delta\text{row, conv}}$ is equal to the sum of $t_{\Delta\text{y, conv}}$ and $t_{\text{return, conv}}$. Summarized:

If S-scanning:

$$t_{\Delta\text{row, conv}} = t_{\Delta\text{y, conv}} \tag{68}$$

If Z-scanning and stage can move diagonally:

$$t_{\Delta\text{row, conv}} = \max(t_{\Delta\text{y, conv}},\ t_{\text{return, conv}}) \tag{69}$$

If Z-scanning and stage cannot move diagonally:

$$t_{\Delta\text{row, conv}} = t_{\Delta\text{y, conv}} + t_{\text{return, conv}} \tag{70}$$

##### Time to next row in FastScan imaging

The time required to move to the next row in FastScan imaging can be calculated in the same manner as for conventional imaging, except that displacements for FastScan FOVs should be used instead of conventional FOVs, and that the return distance (in the case of Z-scanning) is longer if FastScanning is disabled during acceleration and deceleration, due to the extra “ramp-up” distances that are required then at the beginning and end of each row, as well as the distance added by the optional wait time before starting imaging. In this case, the added distance is calculated as:

$$v_{\text{eff}} \cdot t_{\text{wait}} + 2 \cdot (\frac{1}{2} \cdot \frac{v_{\text{eff}}^2}{a}) \tag{71}$$

where the left half is the distance introduced by the wait time, and the right half is the distance introduced by acceleration and deceleration. Another difference with conventional imaging in this situation is that the return distance scales with n images for FastScan instead of with (n-1) images, due to the continuous velocity regime ending at the end of the stabilization cycle of the final image of a row, and not at the start of that cycle time. Otherwise, the calculations are precisely the same as in the previous section.

$$t_{\text{half}\Delta\text{y, FS}} = \sqrt{\frac{2 \cdot \frac{\Delta y_{\text{FS}}}{2}}{a}} \tag{72}$$

$$t_{\text{ramp, Y, FS}} = \min(t_{\text{toVmax}} \, , \; t_{\text{half}\Delta\text{y, FS}}) \tag{73}$$

$$\Delta y_{\text{ramp, FS}} = \frac{a \cdot {t_{\text{ramp, Y, FS}}}^2}{2} \tag{74}$$

$$\Delta y_{\text{atVmax, FS}} = \Delta y_{\text{FS}} - 2 \cdot \Delta y_{\text{ramp, FS}} \tag{75}$$

$$t_{\text{atVmax, Y, FS}} = \frac{\Delta y_{\text{atVmax, FS}}}{v_{\text{max}}} \tag{76}$$

$$t_{\Delta y,FS} = t_{\text{atVmax, Y, FS}} + 2 \cdot t_{\text{ramp, Y, FS}} \tag{77}$$

$$\Delta x_{\text{return, FS}} = n_{\text{FS, X}} \cdot \Delta x_{\text{FS}} \tag{78}$$

If S-scanning:

$$t_{\Delta\text{row, FS}} = t_{\Delta\text{y, FS}} \tag{79}$$

If Z-scanning and stage can move diagonally:

$$t_{\Delta\text{row, FS}} = \max(t_{\Delta\text{y, FS}}, \; t_{\text{return, FS}}) \tag{80}$$

If Z-scanning and stage cannot move diagonally:

$$t_{\Delta\text{row, FS}} = t_{\Delta\text{y, FS}} + t_{\text{return, FS}} \tag{81}$$

#### 1.6 Row imaging time

##### Row imaging time conventional

Finally, to calculate the total imaging time, the imaging time per row is calculated for conventional and FastScan imaging. In conventional imaging, this is calculated as the sum of the exposure times, X-displacements, and settling times. For n images, only n-1 displacements and settling times are required. If the camera readout time is longer than the X-displacement time plus the settling time, then this is used instead.

$$t_{\text{row, conv}} = n_{\text{conv, X}} \cdot t_{\text{exp}} + (n_{\text{conv, X}} - 1) \cdot \max(t_{\text{read}} \, , \; t_{\Delta x,conv} + t_{\text{settling}}) \tag{82}$$

###### Row imaging time FastScan

In FastScan imaging, the travel length for one row was already used above as the return distance $\Delta x_{\text{return, FS}}$, but we call it here $l_{\text{row, FS}}$ for clarity.

$$l_{\text{row, FS}} = \Delta x_{\text{return, FS}} = n_{\text{FS, X}} \cdot \Delta x_{\text{FS}} \tag{83}$$

And the time required to reach the effective velocity $v_{\text{eff}}$ is equal to:

$$t_{\text{toVeff}} = \frac{v_{\text{eff}}}{a} \tag{84}$$

The time to image the row depends on whether the acceleration and deceleration are also included in the imaging of that row (see above). If they are not included, the row time is equal to the sum of the acceleration time, wait time, the time for traveling across the FOVs, and the deceleration time.

$$t_{\text{row, FS}} = 2 \cdot t_{\text{toVeff}} + k \cdot t_{\text{wait}} + \frac{l_{\text{row, FS}}}{v_{\text{eff}}} \tag{85}$$

where k = 1 for a Z-scanning pattern or k = 2 for a S-scanning pattern, as explained before. If the acceleration and deceleration are included, then the row time can be determined in the same manner as $t_{\Delta \text{x, conv}}$ earlier, i.e., by determining whether or not the stage will reach $v_{\text{eff}}$ during this move or not.

$$t_{\text{halfrow, FS}} = \sqrt{\frac{2 \cdot \frac{l_{\text{row, FS}}}{2}}{a}} \tag{86}$$

The ramp time $t_{\text{ramp, X, FS}}$ is then the lowest of $t_{\text{toVeff}}$ and $t_{\text{halfrow, FS}}$. Then:

$$\Delta x_{\text{ramp, FS}} = \frac{a \cdot {t_{\text{ramp, X, FS}}}^2}{2} \tag{87}$$

$$\Delta x_{\text{atVmax, FS}} = l_{\text{row, FS}} - 2 \cdot \Delta x_{\text{ramp, FS}} \tag{88}$$

$$t_{\text{atVmax, X, FS}} = \frac{\Delta x_{\text{atVmax, FS}}}{v_{\text{eff}}} \tag{89}$$

And the total imaging time for the row is thus:

$$t_{\text{row, FS}} = t_{\text{atVmax, X, FS}} + 2 \cdot t_{\text{ramp, X, FS}} \tag{90}$$

#### 1.7 Total scanning time

The total scanning time for conventional imaging in milliseconds then consists of three components. First, the time to image all rows is equal to the time to image one row multiplied by the number of rows. Second, the total time to move between rows is the time to move between two rows multiplied by the number of rows minus one (e.g., 8 rows require 7 moves). Third, after each move to a next row, an additional settling time is required, so the settling time multiplied by the number of rows minus one should also be included.

$$t_{\text{tot, conv}} = n_{\text{conv, Y}} \cdot t_{\text{row, conv}} + (n_{\text{conv, Y}} - 1) \cdot (t_{\Delta \text{row, conv}} + t_{\text{settling}}) \tag{91}$$

For FastScan imaging, the total imaging time is calculated in the same manner:

$$t_{\text{tot, FS}} = n_{\text{FS, Y}} \cdot t_{\text{row, FS}} + (n_{\text{FS, Y}} - 1) \cdot (t_{\Delta \text{row, FS}} + t_{\text{settling}}) \tag{92}$$

#### 1.8 Final optimization

Intuitively, the values found above appear to be the minimal possible imaging times. In some cases however, the total imaging time can actually be reduced further slightly. This can be the case when increasing the number of images in one axis, and thus reducing the FOV size in that axis, allows an increase in the FOV size in the other axis (typically in cases 3 or 4 described in the beginning of the model), and thus a decrease in the number of images in that other axis. If this reduces the overall number of images required for the sample, the imaging time may be reduced (although this is not a strict requirement: some situations were found in which even a slightly higher total number of images could reduce the imaging time). So, to find the true optimal imaging time, a final optimization is required. This final optimization works as follows:

The entire model up until now is run again iteratively for a number of cycles. In each cycle, the number of images required in one axis is incremented by 1, starting from the number of images found above. The optimization is thus split into two halves (denoted test 1 and test 2 in the code), where the first half runs the model for incrementally increasing $n_{\mathrm{X}}$, and the second half runs the model for incrementally increasing $n_{\mathrm{Y}}$. In the first half, $\mathrm{FOV_X}$ is then simply calculated again as the smallest FOV required to image the sample with $n_{\mathrm{X}}$ images, and all further calculations/optimizations of $\mathrm{FOV_X}$ that are discussed in the model are removed. In the second half, the reverse is true, and $\mathrm{FOV_Y}$ is calculated as the smallest FOV required to image the sample with $n_{\mathrm{Y}}$ images, and all further calculations/optimizations of $\mathrm{FOV_Y}$ are removed. At the end of all cycles, each half of the optimization returns the lowest imaging time found as well as the associated FOV size and number of images required. Then, both halves are compared to find the lowest imaging time overall. This optimization is performed separately for conventional ‘start-stop’ imaging and FastScan imaging. Here, the number of incrementation cycles is set to 100, or until the cycles have converged to a solution (i.e., the same solution is returned five times consecutively), which was found to be sufficient for our parameters, but this may have to be increased when dealing with very large numbers of images (e.g., thousands in each axis).
